# Uncued rewards prevent cortical plasticity during learning through local serotonin signaling

**DOI:** 10.64898/2026.12.11.773326

**Authors:** Ajit Ray, Qi Li, Joseph A Christian, Kyle O’Berry, Jonah W Henderson, Rong Xu, Yongxin Zhao, Aryn H Gittis, Alison L Barth

## Abstract

Causal inference is an important function of intelligent systems, implemented by cortical circuitry in the mammalian brain. We investigated how stimulus-reward contingencies modulate input- and target-specific synaptic plasticity in mice learning a whisker-dependent sensory association task (Sensory Association Training; SAT), a form of causal inference learning. When the sensory stimulus perfectly predicted water reward during SAT, thalamocortical inputs onto the layer 1 (L1) dendrites of L2/3 pyramidal neurons in primary sensory cortex strengthened and mice developed strong anticipatory licking to the predictive stimulus. Addition of uncued rewards during training (all-reward SAT; AR-SAT) abolished learning and prevented thalamocortical plasticity. Uncued rewards create uncertainty about causal interactions, and uncertainty has been linked to increased serotonin. Accordingly, local depletion of serotonin fibers in S1BF was sufficient to restore training-related thalamocortical plasticity during AR-SAT. Thus, during conditions where sensory cues are unreliable predictors of reward outcome, serotonin signaling prevents cortical circuit plasticity. These data indicate that serotonin signaling during uncued rewards may be critical in suppressing causal attribution to unreliable sensory cues.

## INTRODUCTION

Connecting sensory information from the world to ethologically important outcomes – causal inference – is an important function of intelligent systems. During association learning, mice demonstrate their understanding that a sensory stimulus leads to a reward by increasing anticipatory licking, a behavioral change that develops over multiple stimulus-reward pairings. Although the training conditions for this type of learning have been well-characterized in psychological studies ^1–7^, the cellular and synaptic events that occur as stimulus-related activity interacts with delayed reward signals remain unclear, despite extensive investigation (see for example ^8–13^). How irrelevant stimuli or non-contingent rewards prevent or erode neural plasticity has been comparatively ignored but can provide critical insights for understanding association learning at the circuit level.

Synaptic plasticity can be a useful read-out for testing hypotheses about how stimulus- and reward-related neural activity interact during ethologically-relevant forms of association learning, but it is critical to identify a defined synaptic pathway for analysis. Higher-order (HO)-thalamus, such as the posterior-medial nucleus of the thalamus (POm) in the somatosensory system or the pulvinar in the visual system, is important for learning and correct task performance ^15–17^, particularly at the early stages of learning ^17–21^. Further, it can facilitate synaptic plasticity at intracortical inputs onto pyramidal (Pyr) neurons ^22^, consistent with a role in learning-related circuit remodeling. New studies suggest that POm thalamic neurons in mice transition to stimulus-dependent bursting activity as learning progresses ^23^. Importantly, synapses from HO-thalamus into sensory cortex are selectively strengthened by stimulus-reward pairing but not when stimuli and rewards are uncoupled (pseudotraining, PSE) ^19^.

We sought to manipulate stimulus-reward contingencies in a whisker-dependent sensory training task, to investigate how the reliability of a stimulus in predicting reward outcome could regulate synaptic plasticity. Prior investigations have shown that stimulus-reward coupling (perfectly predictive of reward) drives synaptic, network, and behavioral plasticity that is markedly different from changes evoked in a separate cohort of animals when stimulus probability is maintained but decoupled from reward (non-predictive) ^19,24–28^. Because L2/3 neurons show characteristic changes in sensory-evoked activity ^27^ and HO-thalamic input strength ^19^ during association learning, we focused on plasticity in this target group of neurons.

Using fluorescently-labeled PSD95 intrabodies for a high-throughput anatomical approach ^20,26^, we quantitatively compared synapses onto L2/3 Pyr neurons in the barrelfield of primary somatosensory cortex (S1BF) in the mouse. This anatomical method has the added advantage of resolving the dendritic compartment(s) where plasticity occurs, which may be critical for understanding mechanisms for circuit reorganization. Stimulus-reward pairing initiated an increase in the anatomical size of HO-thalamic synapses that was restricted to the L1 apical dendrites of Pyr neurons in L2/3. This strengthening was observed during SAT but not PSE. To understand how specific trial types (stimulus-only or reward-only trials) during PSE prevented learning, we carried out a parametric analysis of their effects by varying their probability and monitoring behavioral changes in separate cohorts of mice. Remarkably, the inclusion of only a small number of reward-only trials was sufficient to eliminate learning of the stimulus-reward association and also HO-thalamic plasticity.

Because serotonin is a key neuromodulator implicated in uncertainty such as might be caused by the imperfect association of stimuli and rewards ^30–32^, and serotonin fibers are densely concentrated in L1, we hypothesized that serotonin released during reward-only trials might be responsible for the suppression of thalamocortical plasticity. Indeed, fiber photometry in the dorsal raphe nucleus showed activation of serotonin neurons during reward-only trials. Based on these findings, we locally depleted serotonin fibers in S1BF and restored training-dependent increases in the size of thalamocortical synapses. Thus, unpredicted rewards activate serotonin signaling that drives synaptic depression in sensory cortex, preventing network plasticity that is linked to the development of causal inference.

## RESULTS

### Quantitative anatomical approaches identify synaptic plasticity at POm-L2/3 synapses during learning

Mice were trained in a whisker-based sensory association task, using automated home-cage training of freely-moving animals to enable high-throughput learning without water deprivation ^19,33^. After a brief 2–3 day period of acclimation (ACC) to the training environment, we introduced a brief multi-whisker stimulus using a gentle air-puff directed at the right vibrissae that fully predicted a delayed water reward (Figure 1A–1C). We assessed learning by comparing the rate of anticipatory licking in the 300 ms before water delivery on stimulus trials compared to no-stimulus (“blank”) trials (Figure 1D and 1E). Mice developed a significant increase in stimulus- *vs* blank-associated anticipatory licking by the end of the first day of SAT (Figure 1F and 1G), a difference that increased with further training (Figure 1H).

**Figure 1.**
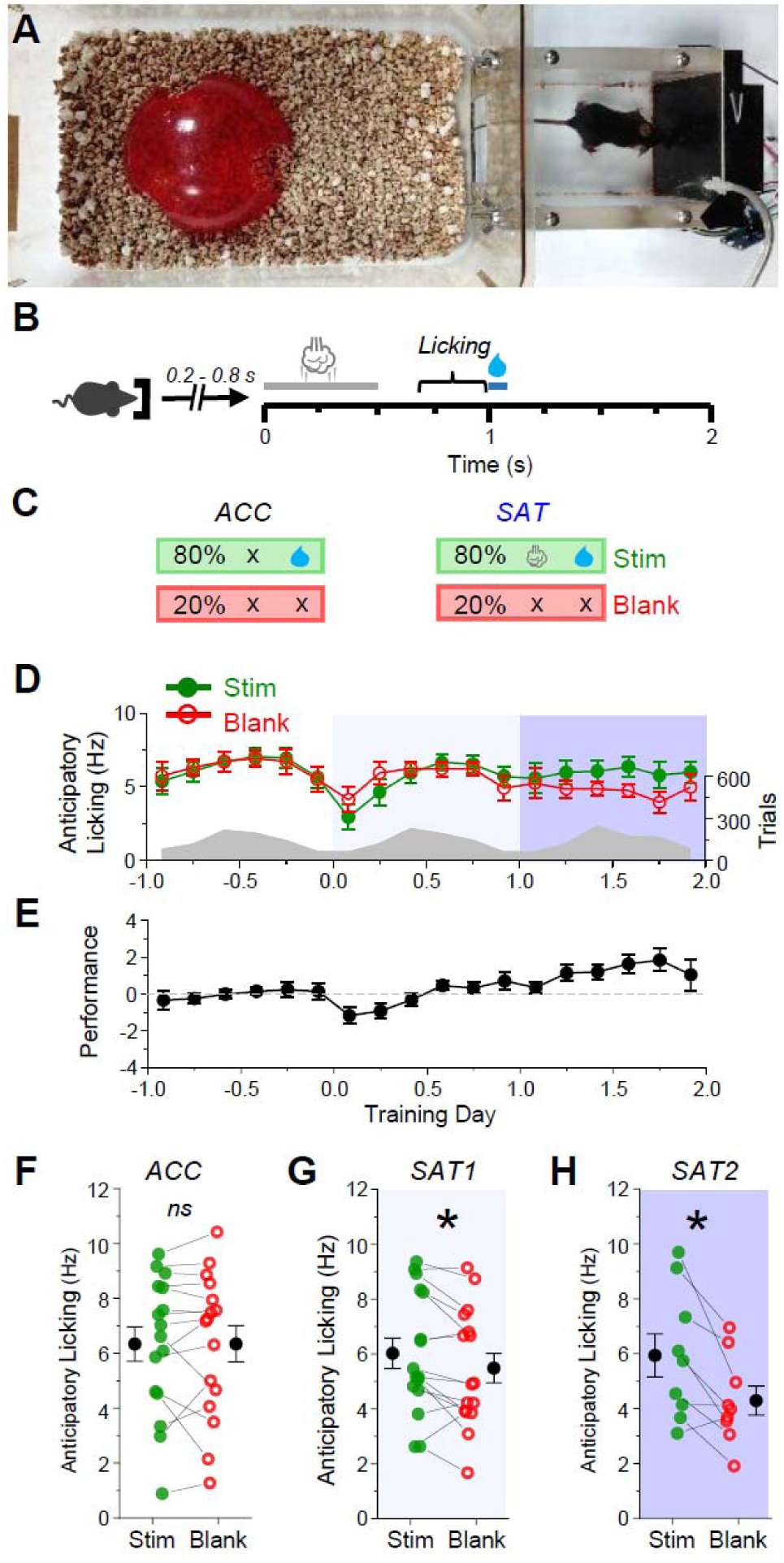
Anticipatory licking to a sensory-predictive multiwhisker stimulus increases over training. (A) Automated training cage for sensory association training (SAT). (B) Task structure. A nose poke causes an IR-beam break and initiates a random delay (200–800 ms), followed by a gentle air-puff (multi-whisker stimulus; 500 ms), a delay period (500 ms), and water (reward) delivery. (C) Trial distribution during cage acclimation (ACC; 80% water, 20% blank) and SAT (80% stimulus+water, 20% blank with no stimulus or water). (D) Anticipatory lick frequency for water or stimulus+water trials (green circles) and blank trials (open red circles) during ACC and SAT. Light and dark blue shaded areas indicate SAT days 1 and 2 respectively. During ACC (no stimulus), the 80% water trials were compared with the 20% blank. Gray, average daily trial number. *N* = 16 mice (includes mice from both training groups). (E) Performance, defined as the difference between licking on stimulus *vs* blank trials (L_Stimulus_ − L_Blank_) from (D). Gray dashed line, zero performance. (F–H) Anticipatory licking to stimulus (green) *vs* blank (red) trials for individual mice over the last 20% of trials on the final ACC day (F; *N* = 16 mice from both training groups), SAT1 (G; *N* = 16 mice; \**p* = 0.028), and SAT2 (H; *N* = 9 mice; \**p* = 0.018). Paired t-tests; *ns*, not significant. Dot plots show mean ± SEM and individual animal licking rates.

Changes in synaptic strength can be detected either functionally, through electrophysiological methods, or anatomically, using fluorescence-based measurements of synapse size ^26,34–36^. Because learning-related plasticity in sensory cortex is input and target-specific, assessment of synaptic strength should isolate specific pre- and postsynaptic partners. We used the PSD95-FingR intrabody to label excitatory synapses onto L2/3 Pyr neurons in Drd3-Cre transgenic mice. Mice were also injected with AAV-tdTomato into the HO-thalamic area POm to detect putative thalamocortical synapses in S1BF, and in some cases with a Cre-dependent CFP to label dendrites of Pyr neurons (Figure 2A–2C).

**Figure 2.**
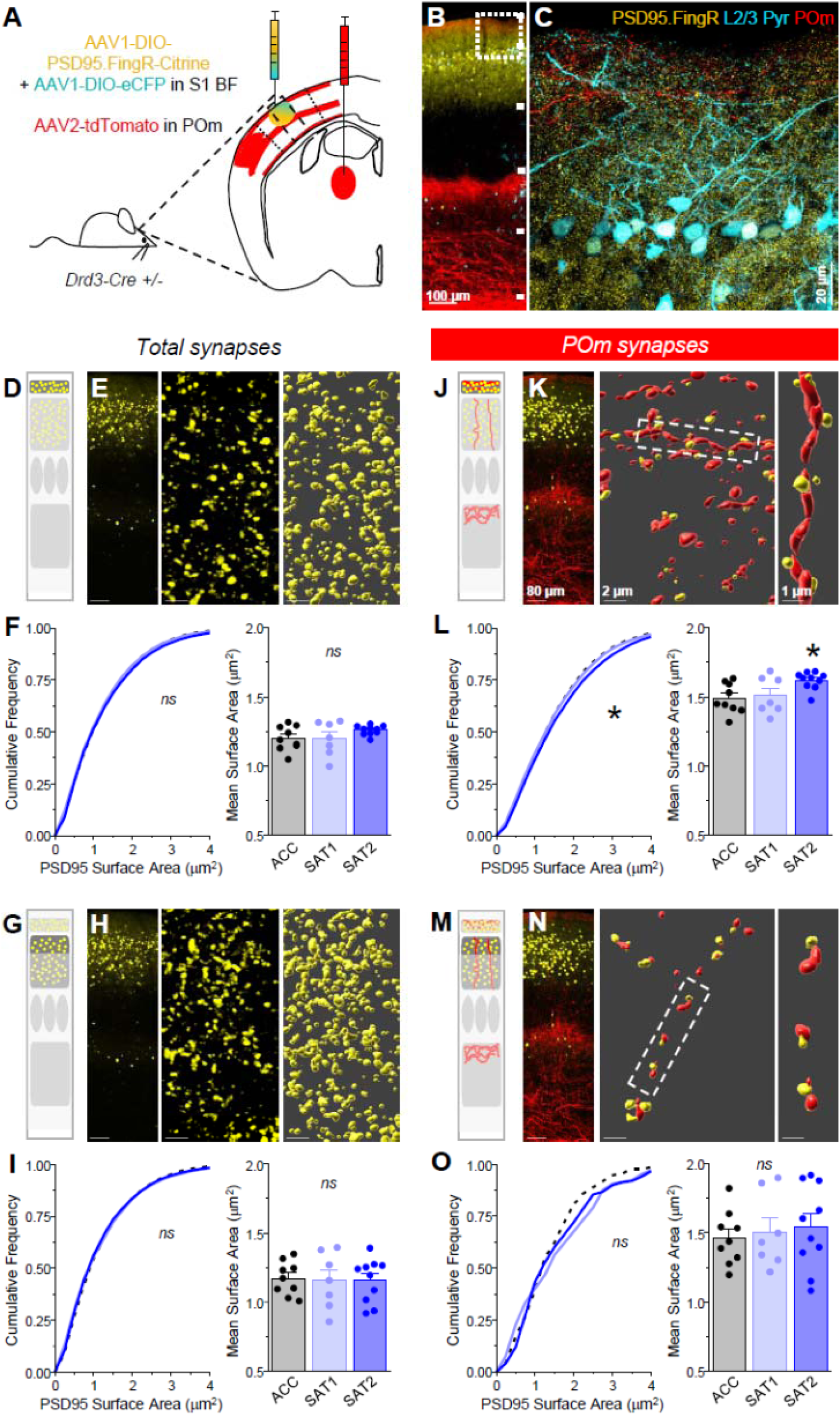
L1-specific increase in size of POm synapses onto L2/3 Pyr neurons during SAT. (A) Labeling strategy to identify POm–L2/3 Pyr synapses in fixed tissue. Cre-dependent PSD95.FingR-Citrine virus (yellow) was injected into S1BF of Drd3-Cre mice to label L2/3 Pyr neuronal synapses, and POm neurons were transduced with tdTomato virus (red). Some mice were also co-transduced with Cre-dependent CFP virus for cell fills (cyan; not used for analysis). (B) Low magnification image of PSD95.FingR-Citrine and CFP labeled L2/3 Pyr neurons, with POm axons innervating L1 and L5a. (C) High magnification image showing L1–2. (D–F) Total PSD95 puncta analysis in L1. (D) Schematic of analysis location in S1BF. (E) PSD95 puncta across the S1BF column (*left*); zoomed ROI of L1 showing PSD95 puncta (*middle*); and Imaris reconstruction of PSD95 puncta (*right*). (F) Puncta size for ACC, SAT1, and SAT2: cumulative distribution histograms (*left*) and per-animal means (*right*). *N* = 9 (ACC), 7 (SAT1) and 10 (SAT2) mice; *n* = 9,000, 7,000 and 10,000 synapses respectively (1000 synapses subsampled per mouse). (G–I) As in (D–F), but for total PSD95 puncta analysis in L2. *N* = 9 (ACC), 7 (SAT1) and 10 (SAT2) mice; *n* = 9,000, 7,000 and 10,000 synapses respectively. (J–L) POm-assigned PSD95 puncta analysis in L1. (J) Schematic of analysis location in S1BF. (K) PSD95 puncta and characteristic POm axon innervation pattern across the S1BF column (*left*); zoomed ROI of L1 showing Imaris reconstructed POm boutons (red) and POm-assigned PSD95 puncta (yellow) (*middle*); zoom of one POm axon segment (*right*; dashed box from middle panel). POm-assigned synapses were defined as a subset of total PSD95 puncta that were located ≤ 0.15 μm of reconstructed POm boutons, i.e., synapses “touching” boutons within diffraction limits. (L) Puncta size, as in (F). *N* = 9 (ACC), 7 (SAT1) and 10 (SAT2) mice; *n* = 9,000, 7,000 and 10,000 synapses respectively; \**p* = 0.012 (uncorrected), \**p* = 0.038 (Holm-Bonferroni corrected), ACC *vs* SAT2, permutation test (*left*); \**p* < 0.05 for ACC *vs* SAT2, Holm-Bonferroni corrected *post hoc* test after one-way ANOVA (*right*). (M–O) As in (J–L), but for POm-assigned PSD95 puncta analysis in L2. *N* = 9 (ACC), 7 (SAT1) and 10 (SAT2) mice; *n* = 135, 105 and 150 synapses respectively (15 synapses subsampled per mouse). Data are mean ± SEM. Except in (L), no differences were significant (permutation tests followed by Holm-Bonferroni corrections for distributions, one-way ANOVA for bar graphs, *ns*). See also Figures S1–S4.

After training, confocal image stacks were collected from superficial layers of S1BF. Images were analyzed in Imaris to quantify puncta properties and alignment to POm axons (Figure 2D and 2E). Postsynaptic PSD95 puncta from superficial layers of S1BF were rendered as objects and compared across mice from ACC, SAT1 and SAT2 groups (Figure 2F). Cumulative distribution histograms of thousands of puncta revealed no detectable shift in puncta size with training in L1 (or in L2; Figure 2G–2I), and no significant difference when puncta size was compared across individual animals (L1 total synapses: ACC 1.200 ± 0.030 *vs* SAT1 1.199 ± 0.047 *vs* SAT2 1.260 ± 0.011 μm^2^; one-way ANOVA *F*(2,23) = 1.520, *p* = 0.240; L2 total synapses: ACC 1.172 ± 0.041 *vs* SAT1 1.155 ± 0.078 *vs* SAT2 1.158 ± 0.050 μm^2^; one-way ANOVA *F*(2,23) = 0.027, *p* = 0.974).

Electrophysiological recordings in L2/3 Pyr neurons indicate SAT enhances HO-thalamocortical synaptic strength after the second day of training, measured with ChR2 expressed in POm for pathway-specific analysis ^19^. To confirm this anatomically, digitally-rendered PSD95 puncta were aligned with POm axons to evaluate changes on L2/3 Pyr dendrites in L1 (Figure 2J–2L) — where POm inputs are concentrated — and in L2 (Figure 2M–2O). The size of these putative thalamocortical synapses increased at SAT2, specifically in L1 where POm axons arborize, significant both in the cumulative distribution analysis and in the across-animal average, with an 8.7% increase in mean puncta size (Figure 2L; L1 POm synapses: ACC 1.489 ± 0.036 *vs* SAT1 1.511 ± 0.051 *vs* SAT2 1.619 ± 0.020 μm^2^, one-way ANOVA *F*(2,23) = 4.394, *p* = 0.024), and was not observed for POm-aligned puncta in L2 (Figure 2O; L2 POm synapses: ACC 1.462 ± 0.065 *vs* SAT1 1.507 ± 0.102 *vs* SAT2 1.541 ± 0.096 μm^2^; one-way ANOVA *F*(2,23) = 0.215, *p* = 0.808). Changes were not observed for PSD95 puncta adjacent to, but not overlapping with, POm axons in L1 or L2 (0.5–1 μm distance threshold; Figure S1; L1 POm-adjacent synapses: ACC 1.218 ± 0.030 *vs* SAT1 1.212 ± 0.048 *vs* SAT2 1.300 ± 0.020 μm^2^, one-way ANOVA F(2,23) = 2.587, *p* = 0.097; L2 POm-adjacent synapses: ACC 1.267 ± 0.037 *vs* SAT1 1.255 ± 0.107 *vs* SAT2 1.325 ± 0.067 μm^2^; one-way ANOVA *F*(2,23) = 0.294, *p* = 0.748). Thus, SAT drives an input- and target-specific strengthening of POm–L2/3 Pyr connections. This fluorescence-based detection of putative thalamocortical synapses is diffraction-limited and thus will include some puncta that are adjacent to but not synaptically connected with the labeled presynaptic bouton (Figure S2; ∼40% false-positive rate of POm-assignment for all analyzed puncta). The true increase in POm synapse size is therefore likely larger than our estimate.

Previous electrophysiological recordings show that plasticity at POm inputs onto L5 Pyr neurons is transient, even as animals continue training ^20^. To test whether increased POm-aligned PSD95 puncta size was sustained in expert animals, we examined mice after 5 days of SAT against ACC controls that spent 7 days in the training cage. However, PSD95 puncta size did not increase further but renormalized to control levels (Figure S3; L1 total synapses: ACC 1.198 ± 0.036 *vs* SAT5 1.226 ± 0.015 μm^2^, unpaired *t*(13) = −0.734, *p* = 0.476; L2 total synapses: ACC 1.148 ± 0.075 *vs* SAT5 1.133 ± 0.038 μm^2^; unpaired *t*(13) = 0.181, *p* = 0.859; L1 Pom synapses: ACC 1.492 ± 0.047 *vs* SAT5 1.538 ± 0.020 μm^2^, unpaired *t*(13) = −0.943, *p* = 0.362; L2 POm synapses: ACC 1.480 ± 0.111 *vs* SAT5 1.477 ± 0.095 μm^2^; unpaired *t*(13) = 0.020, *p* = 0.984). At no stage of training did we observe a significant correlation between POm-aligned PSD95 puncta size and performance (Figure S4). Thus, HO-thalamocortical plasticity is an early and transient stage of circuit reorganization.

### Pseudotraining does not drive POm plasticity

During SAT, multi-whisker stimuli are always followed by a water reward. To determine whether this plasticity was driven by repeated whisker stimulation or by the predictive value of the whisker stimulus itself, we exposed animals to a PSE, where whisker stimulation was decoupled from reward outcome (Figure 3A).

**Figure 3.**
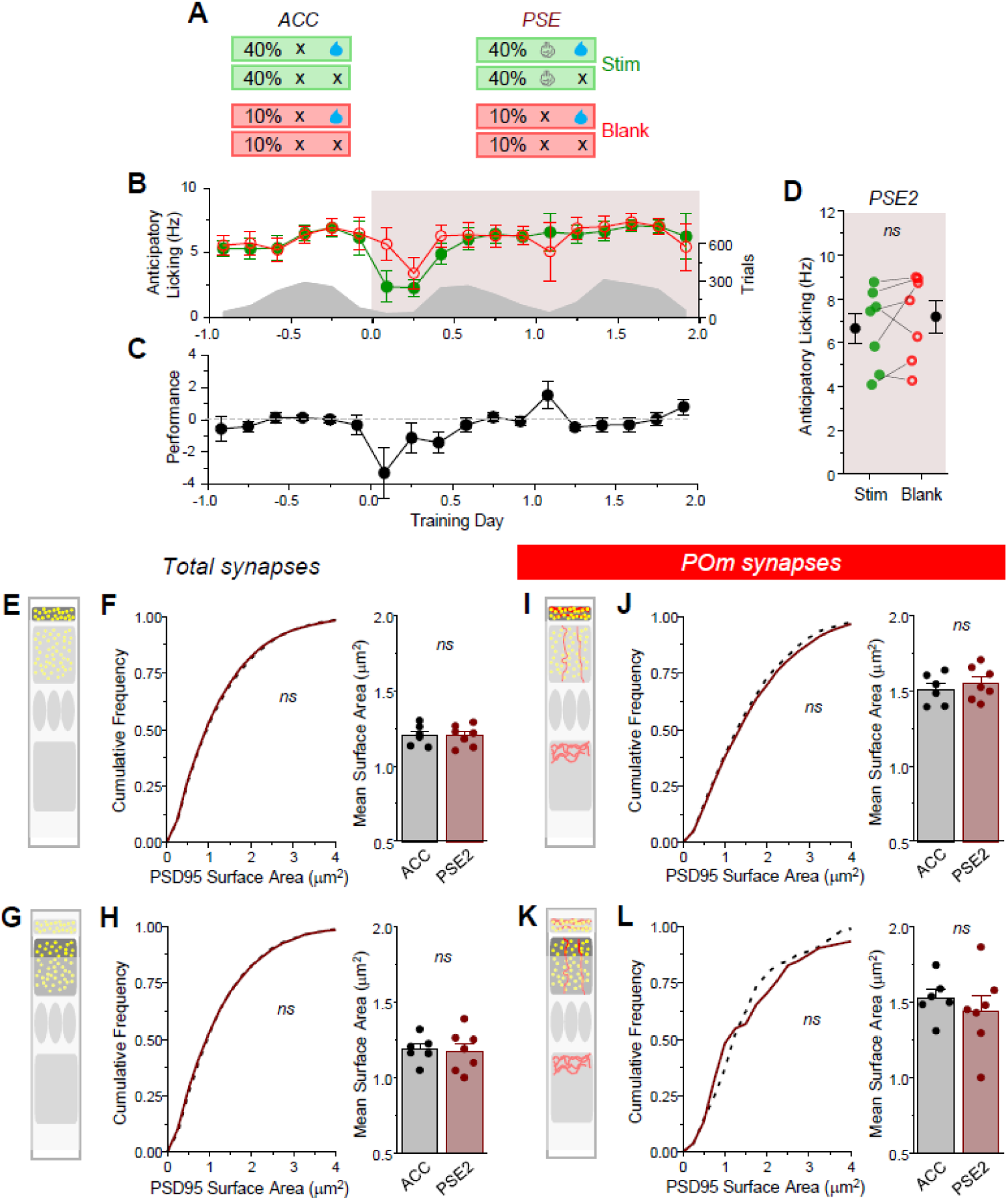
Pseudotraining does not drive learning or thalamocortical plasticity in L1. (A) Stimulus and reward contingencies during ACC and pseudotraining (PSE). (B–D) Mouse behavior, as in Figures 1D, 1E, and 1H. (B) Anticipatory lick frequency for stimulus trials (green circles) or non-stimulus (blank; open red circles) trials; red shading, PSE. Gray, average daily trial number. (C) Performance, L_Stimulus_ − L_Blank_, from (B). Gray dashed line, zero performance. (D) Individual-animal anticipatory licking to stimulus (green) *vs* blank (red) trials over the last 20% of trials for the PSE day 2 (PSE2); paired t-test. *N* = 7 mice. (E and F) Total PSD95 puncta analysis in L1. (E) Schematic of analysis location in S1BF. (F) Puncta size for ACC *vs* PSE2: cumulative distribution histograms (*left*) and per-animal means (*right*). *N* = 6 (ACC) and 7 (PSE2) mice; *n* = 6,000 and 7,000 synapses respectively (1,000 synapses subsampled per mouse). (G and H) As in (E and F), but for total PSD95 puncta analysis in L2. *N* = 6 (ACC) and 7 (PSE2) mice; *n* = 6,000 and 7,000 synapses respectively. (I and J) POm-aligned PSD95 puncta analysis in L1, as in (E and F). *N* = 6 (ACC) and 7 (PSE2) mice; *n* = 2,400 and 2,800 synapses respectively (400 synapses subsampled per mouse). (K and L) POm-aligned PSD95 puncta analysis in L2, as in (G and H). *N* = 6 (ACC) and 7 (PSE2) mice; *n* = 90 and 105 synapses respectively (15 synapses subsampled per mouse). Data are mean ± SEM; (D) also shows individual animals. No differences were significant (permutation tests for distributions, unpaired t-tests for bar graphs; *ns*).

Although these animals received a similar proportion of whisker stimulus trials (80%), the water reward followed only half of the stimulus trials. Additionally, water was delivered on half of the no-stimulus (blank) trials. Thus, PSE included both stimulus-only and reward-only trials. During PSE, mice did not develop a stimulus-associated anticipatory licking response (Figure 3B–3D).

PSD95 puncta were isolated from L1 and L2 of S1BF in ACC and PSE mice. Because POm plasticity was not detected until SAT2, we focused our analysis on the second day of PSE (PSE2). We observed no significant difference for all PSD95 puncta (total synapses) in either the cumulative distribution of synapse size or the across-animal means in either L1 or L2 (Figure 3E–3H; L1 total synapses: ACC 1.204 ± 0.028 *vs* PSE2 1.202 ± 0.027 μm^2^, unpaired *t*(11) = 0.054, *p* = 0.958; L2 total synapses: ACC 1.186 ± 0.036 *vs* PSE2 1.176 ± 0.052 μm^2^; unpaired *t*(11) = 0.151, *p* = 0.882). POm-aligned PSD95 puncta also showed no significant shift in size, by either the cumulative distribution histogram or the across-animal mean (Figure 3I–3L; L1 POm synapses: ACC 1.510 ± 0.042 *vs* PSE2 1.551 ± 0.042 μm^2^; unpaired *t*(11) = −0.686, *p* = 0.507; L2 POm synapses: ACC 1.527 ± 0.058 *vs* PSE2 1.442 ± 0.100 μm^2^; unpaired *t*(11) = 0.698, *p* = 0.500). Because PSE maintains the proportion of stimulus trials during training, we hypothesized that the contingency of reward on the stimulus is a key variable in driving synaptic strengthening during SAT.

### Effects of stimulus-only and reward-only trials on learning

Animals did not develop stimulus-associated licking during PSE, indicating that the stimulus did not acquire value in predicting trial outcome. PSE contained two types of trials not present in SAT — stimulus-only trials and reward-only trials — suggesting that one or both might be critical in degrading this association. We thus tested whether the addition of stimulus-only trials or reward-only trials would be more effective at interrupting learning.

Psychological studies and modeling have evaluated the effects of stimulus-only trials on association learning ^2–5,7^. In general, the addition of non-reinforced conditioned stimuli does not impair, and may even invigorate association learning. We parametrically evaluated the effect of stimulus-only trials on learning. Stimulus probability was maintained at 80% of trials, as in SAT and PSE. Stimulus-only trials made up 20–40% of all trials, and animals were trained for 5 days (Figure 4A–4C). Stimulus-associated anticipatory licking was compared with licking on non-stimulus (blank) trials for each training day.

**Figure 4.**
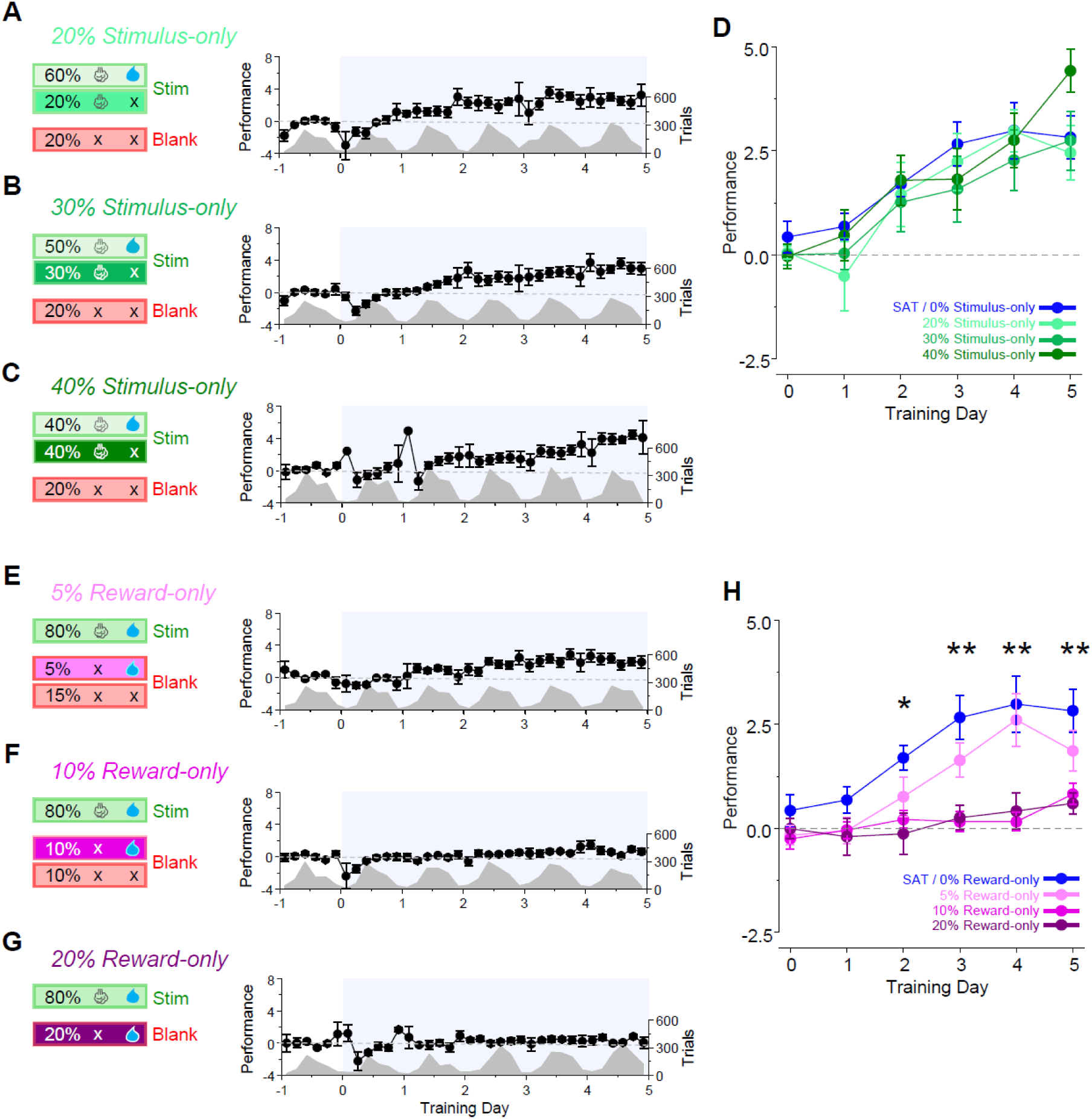
Reward-only but not stimulus-only trials potently suppress learning. (A) *Left*, schematic for addition of 20% stimulus-only trials, maintaining 20% no-stimulus, no-reward trials (all-blank) as in standard SAT. *Right*, performance (L_All-Stimulus_ − L_All-Blank_) during ACC and training (blue shading). Gray dashed line, zero performance; gray average daily trial number. *N* = 9 mice. (B–C) As in (A) but for 30% stimulus-only trials (B; *N* = 10 mice) and 40% stimulus-only trials (C; *N* = 9). (D) Averaged end-of-day performance (last 20% trials) for each stimulus-only probability. Blue, standard SAT (0% stimulus-only, 5 days of training; mice from Figure S3 + 2 additional mice whose training interleaved with stimulus-only groups, *N* = 10) plotted for reference. Data are mean ± SEM. No significant differences (linear mixed effects model with Holm-Bonferroni corrected *post hoc* tests comparing within-day across-groups, *ns*). (E–G) As in (A–C), with 5% (E; *N* = 10), 10% (F; *N* = 13) or 20% (G; *N* = 8) reward-only trials added, keeping 80% stimulus+reward trials as in standard SAT. Performance graph indicates (L_Stimulus_ − L_No-Stimulus_) during ACC and training (blue shading). (H) As in (D), but for reward-only probabilities. \**p* < 0.05, \*\**p* < 0.01, 10% and 20% reward-only *vs* standard SAT on SAT days 2–5. See also Figure S5.

Irrespective of the fraction of stimulus-only trials, animals rapidly learned to use the stimulus to guide anticipatory licking and performance increased steadily over the training period (Figure 4D). Even when half of stimulus trials were unrewarded (40% stimulus-only), animals still learned to use the stimulus to predict reward delivery (SAT day 5: 40% stimulus-only trials 4.42 ± 0.51 *vs* original SAT with 0% stimulus-only trials 2.82 ± 0.52 Hz). Thus, stimulus-only trials do not interfere with the development of sensory association.

We also evaluated the effect of reward-only trials during training (also known as extra unconditioned stimuli [US], intertrial US, or non-contingent reinforcement). For simplicity, we refer to these trials as reward-only or uncued rewards. Earlier experimental and computational studies have shown that uncued rewards during training can impair acquisition of stimulus-reward associations ^1,2,6,37^. To systematically evaluate the effect of uncued rewards, we trained mice on new contingencies where the stimulus-reward coupling was maintained at 80% (as in Figure 1) with varying frequencies of reward-only trials. We systematically compared the effects of adding 5, 10, and 20% reward-only trials on stimulus-associated anticipatory licking in different cohorts of mice. No-stimulus, no-reward trials made up the remainder (Figure 4E–4G).

Mice trained with 5% reward-only trials showed delayed learning, increasing anticipatory licking to the stimulus, after 3 days. Higher frequencies of reward-only trials (10% and 20%) profoundly impaired learning; even 5 days of training failed to produce a significant difference in anticipatory licking between stimulus *and* no-stimulus trials (Figure 4H; SAT day 5: 5% reward-only trials 1.86 ± 0.63 *vs* 10% reward-only trials 0.82 ± 0.25 *vs* 20% reward-only trials 0.60 ± 0.25 *<u>vs</u>* original SAT with 0% reward-only trials 2.82 ± 0.52 Hz). Thus, although reward-only trials were infrequent compared to stimulus-reward trials – making up 1/5 or even 1/10 of total trials – they disproportionately influenced learning.

Training with 80% stimulus-reward and 20% reward-only trials eliminates the no-stimulus, no-reward trials present in SAT and PSE. However, no-stimulus, no-reward trials convey important information about reward outcome. To investigate whether including these trials could enhance learning outcome, we trained a separate group of animals in which 60% of trials were stimulus-reward (similar to Figure 4A), 20% were reward-only (similar to Figure 4G), and 20% were no-stimulus, no-reward (Figure S5). Adding no-stimulus, no-reward trials did not rescue learning (SAT day 5 performance 0.34 ± 0.26 Hz). Therefore, reward-only trials have a selective and potent effect in degrading the predictive value of the stimulus for driving behavioral change.

### Reward-only trials prevent POm plasticity

Parametric analysis of stimulus-only and reward-only trials in Figure 4 suggests that the reward-only trials during PSE might be responsible for both the lack of learning and the absence of plasticity at POm-aligned synapses. To determine whether the addition of reward-only trials influences synaptic strengthening at POm inputs onto L2/3 Pyr neurons, we trained an additional cohort of PSD95-FingR-injected mice with 80% stimulus-reward trials and 20% reward-only trials (all-reward-SAT, AR-SAT). As in Figure 4G and 4H, these mice also failed to develop stimulus-associated anticipatory licking after 2 days of training (Figure 5A–5D).

**Figure 5.**
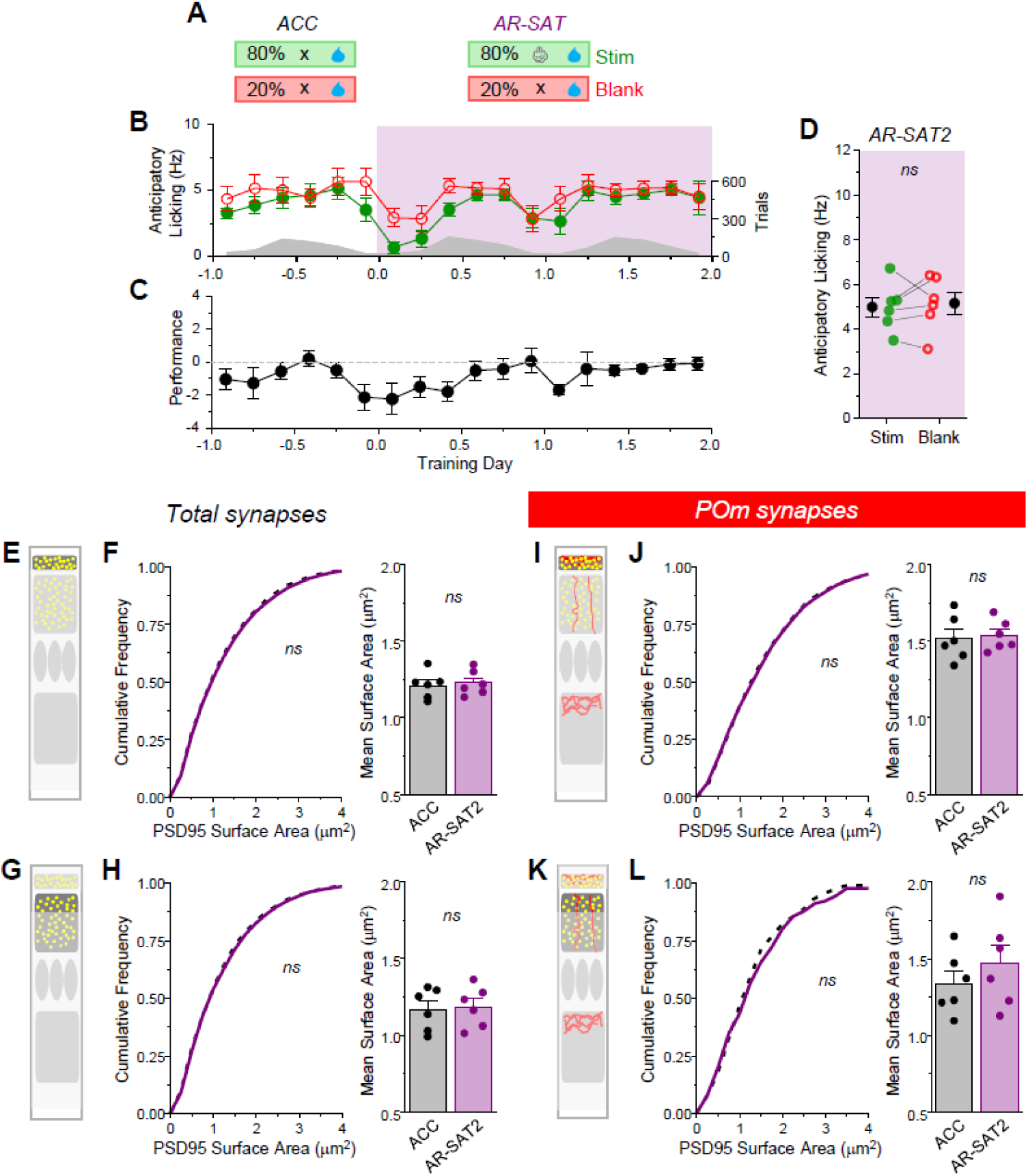
Addition of uncued rewards during SAT prevents both learning and thalamocortical plasticity. (A) Stimulus and reward contingencies during ACC and all-reward SAT (AR-SAT). (B–D) Mouse behavior, as in Figures 1D, 1E, and 1H. (B) Anticipatory lick frequency for stimulus trials (green circles) and reward-only (blank; open red circles) trials; mauve shading, AR-SAT. Gray, average daily trial number. (C) Performance (L_Stimulus_ − L_Blank_) from (B). Gray dashed line, zero performance. (D) Individual-animal anticipatory licking to stimulus (green) *vs* blank (red) trials over the last 20% of trials on AR-SAT day 2 (AR-SAT2); paired t-test. *N* = 6 mice. (E and F) Total PSD95 puncta analysis in L1. (E) Schematic of analysis location in S1BF. (F) Puncta size for ACC *vs* AR-SAT2: cumulative distribution histograms (*left*) and per-animal means (*right*). *N* = 6 mice per group; *n* = 6,000 synapses per group (1,000 synapses subsampled per mouse). (G and H) As in (E and F), but for total PSD95 puncta analysis in L2. *N* = 6 mice per group; *n* = 6,000 synapses per group. (I and L) POm-aligned PSD95 puncta analysis in L1, as in (E and F). *N* = 6 mice per group; *n* = 3,000 synapses per group (500 synapses subsampled per mouse). (K and L) POm-aligned PSD95 puncta analysis in L2, as in (G and H). *N* = 6 mice per group; *n* = 90 synapses per group (15 synapses subsampled per mouse). Data are mean ± SEM; (D) also shows individual animals. No differences were significant (permutation tests for distributions, unpaired t-tests for bar graphs; *ns*).

Analysis of total synapses in L1 and L2 showed no change in synapse size, either in the cumulative distribution of thousands of synapses from all animals or in the across-animal mean (Figure 5E–5H; L1 total synapses: ACC 1.213 ± 0.036 *vs* AR-SAT2 1.228 ± 0.033 μm^2^; unpaired *t*(10) = −0.295, *p* = 0.774; L2 total synapses: ACC 1.170 ± 0.056 *vs* AR-SAT2 1.187 ± 0.055 μm^2^; unpaired *t*(10) = −0.204, *p* = 0.843). Digital alignment of rendered PSD95 puncta with tdTomato-labeled POm axons from AR-SAT mice also showed no significant increase in thalamocortical synapse size by either the cumulative distribution or the across-animal mean (Figure 5I–5L; L1 POm synapses: ACC 1.517 ± 0.060 *vs* AR-SAT2 1.538 ± 0.041 μm^2^; unpaired *t*(10) = −0.280, *p* = 0.785; L2 POm synapses: ACC 1.340 ± 0.082 *vs* AR-SAT2 1.473 ± 0.117 μm^2^; unpaired *t*(10) = −0.933, *p* = 0.373). We conclude that the addition of reward-only trials is sufficient to suppress or reverse synaptic plasticity that can be induced by stimulus-reward pairing during SAT.

### Serotonergic neurons are active during uncued rewards

Reward-only trials erode the causal inference reflected in anticipatory licking to reward following the multi-whisker stimulus and also potently prevent or reverse thalamocortical synaptic plasticity. How does this occur? Reward-only trials might generate uncertainty, presented as an error signal to the brain as it tries to develop a predictive model about stimulus-related trial outcome. Although dopamine has been extensively investigated as a reward-prediction error signal, dopamine fibers are sparse in sensory cortex ^38^. Serotonin is a key neuromodulator implicated in both learning and uncertainty. Serotonergic neurons can be activated by reward signals ^32,39,40^, and can acquire cue-related responses during sensory learning ^41,42^, as well as influence learning rates under some conditions ^30,43,44^. Beyond the initial phases of learning, serotonin has been shown to be important for cognitive flexibility during reversal learning ^30,39,45^. Activation of the serotonin system has also been linked to higher-order cognitive variables such as uncertainty ^30^, patience ^31^, salience ^46^, and surprise ^39^, suggesting that serotonin is regulated by a complex drive during behaviorally-relevant conditions.

Serotonin has diverse synaptic and network-level effects on cortical circuits: it can trigger synaptic depression ^9^, reduce network activity ^47^ and increase local inhibition ^48^. In addition, serotonergic axons densely arborize in L1 of the neocortex, where POm synapses target L2/3 Pyr dendrites. Based upon these observations, we hypothesized that uncued rewards might be associated with elevated serotonergic activity.

To monitor serotonergic neuron activity as animals acclimated to our freely-moving training paradigm, we expressed GCaMP8s in SERT-Cre mice implanted with an optical fiber in the dorsal raphe nucleus (DRN; Figure 6A and 6B). Mice were placed in the training environment for 1 h each day with a tether for imaging DRN fluorescence and water-deprived to encourage entry into the lick-port.

**Figure 6.**
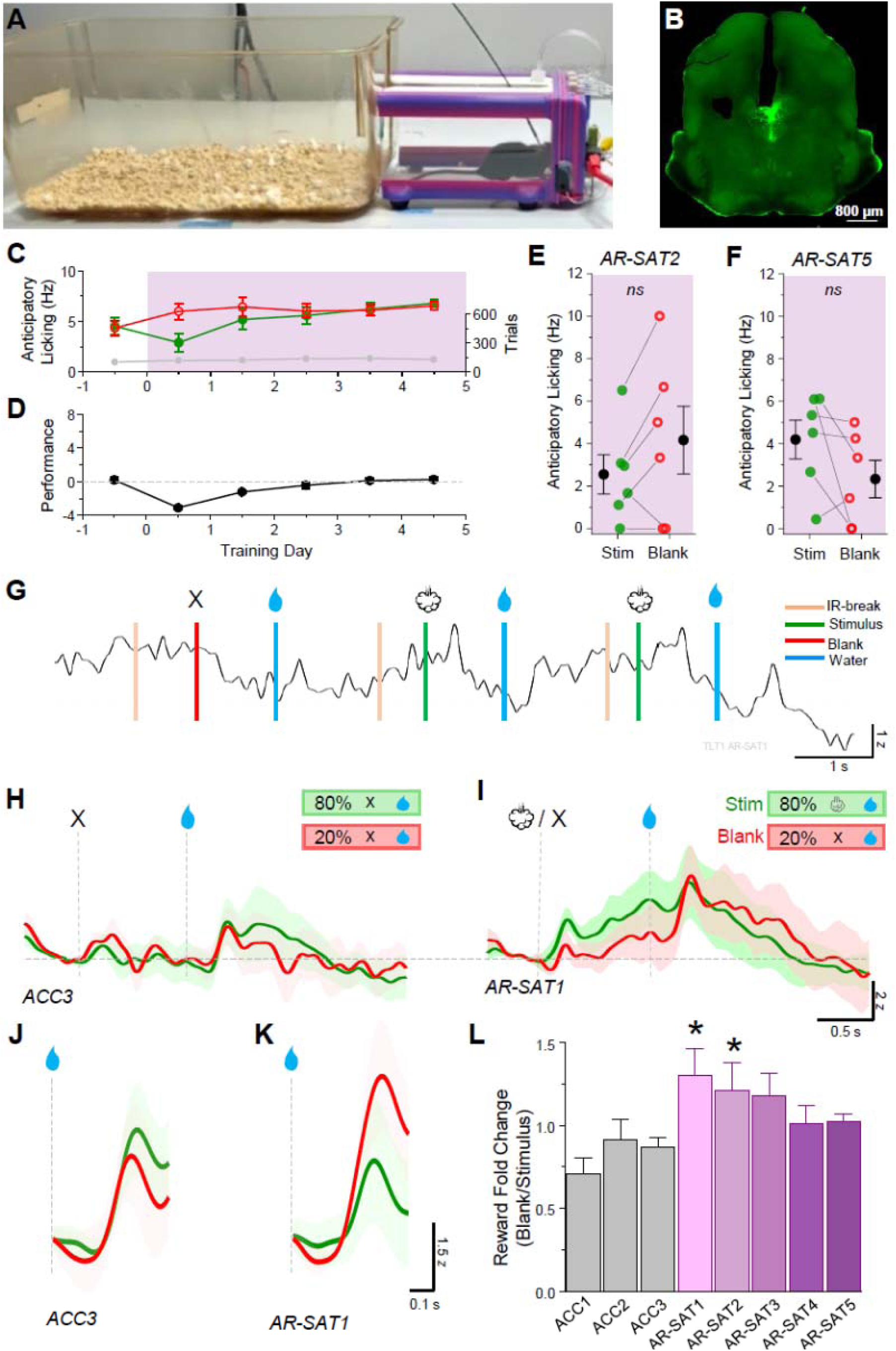
Uncued rewards trigger increased serotonin neuron activity in the DRN. (A) Automated training cage for DRN fiber photometry in freely moving mice during AR-SAT (contingencies as in Figure 5). After 1 day of habituation, animals underwent 3 days of ACC and 5 days of AR-SAT. (B) Coronal section from a SERT-Cre mouse showing GCaMP8s (green) in DRN serotonin neurons; the black cylindrical cut marks the optic fiber implanted over the DRN. (C–F) Behavior, as in Figures 5B–5D, with individual-animal licking over the last 20% of trials on AR-SAT2 (E) and AR-SAT5 (F). Paired t-tests; no differences were significant, *ns. N* = 6 mice. (G) Example *z*-scored GCaMP8s signal (detrended ΔF_465−405_/F_405_) from one mouse during an AR-SAT1 session. For this example, *z*-scoring was done for the entire session. Colored vertical lines, behavioral event onsets. (H and I) Mean peri-event time histograms (PETHs) aligned to stimulus onset on ACC3 (H) and AR-SAT1 (I), for stimulus+reward (green) and reward-only (red) trials. Each animal’s trial-averaged signal was *z*-scored to a baseline period of 100–300 ms before stimulus onset. This was then averaged across animals for the mean PETH. Lighter shading around mean PETHS indicates ± SEMs. Window, −0.5–3 s from stimulus onset (−1.5–2 s from water delivery). Air-puffs preceded water only during AR-SAT. (J and K) As in (H and I), aligned to water delivery (baseline 100–300 ms before reward; window 0–0.5 s after water delivery). (L) Peak reward-evoked response on blank trials divided by that on stimulus+reward trials (*z*-scored to the pre-reward baseline; peak within 0–0.75 s of water delivery), averaged per mouse for each training session (ACC1–3, AR-SAT1–5). Values > 1 indicate a larger response to uncued than to cued rewards. Data are mean ± SEM across mice; *N* = 6 mice. Data were analyzed with a linear mixed-effects model with training phase (ACC *vs* SAT) and session (nested within phase, day of training) as fixed effects and random intercepts for mouse and for mouse × training phase. The ratio increased between training phase (F(1,12.7) = 9.63, *p* = 0.009); no difference across sessions within a phase (F(6,31.8) = 1.14, *p* = 0.36). Relative to the ACC baseline (mean of ACC1–3), AR-SAT1 (\**p* = 0.011) and AR-SAT2 (\**p* = 0.048) were higher (Holm-Bonferroni corrected *post hoc* tests).

Mice were trained using the AR-SAT paradigm. As in Figure 4, animals did not demonstrate any stimulus-associated increase in anticipatory licking in this modified training paradigm (Figure 6C–6F).

We first determined whether water was a sufficient trigger for reward-related serotonin activation and whether this response is maintained over time or habituated with repeated exposure. Fluorescence signal at water delivery developed by the second day of ACC and was maintained in both the ACC and SAT period (Figure 6G–6I). Thus, water is sufficient to drive activity in serotonin neurons in water-deprived mice.

We used this concentrated, 1 h daily training to compare fluorescence signals between the stimulus-reward and the reward-only trials. As observed in prior studies using other sensory cues ^39,41,46^, serotonin neurons developed a stimulus-related response on the first day of delivery of the multi-whisker stimulus that ramped up to reward delivery and became more prominent as training continued (Figure 6I). Reward-related responses on stimulus-reward trials showed a similar peak as during ACC, but because activity began at stimulus onset, the instantaneous increase at reward delivery was lower than during ACC (Figure 6J–6L).

As expected, reward-only trials showed no stimulus-related activity (Figure 6I). We compared the stimulus-related and reward-related peaks, measured relative to the pre-stimulus period (for the stimulus) or the pre-reward period (for the reward). On reward-only trials, the reward-related transient relative to the period immediately preceding water release was significantly larger than on stimulus-reward trials (Figure 6K), where the preceding ramp in fluorescence reduced the amplitude of the relative change (Figure 6L). Thus, water delivery alone is sufficient to activate serotonin neuron activity in the DRN for this training paradigm, and the timing and duration of this activity differentiates stimulus-reward from reward-only trials.

### Local serotonin depletion restores POm plasticity

We hypothesized that serotonin signaling during uncued rewards was responsible for eliminating training-induced HO-thalamocortical plasticity in S1BF. Although optogenetic suppression of serotonergic neurons could be used to control reward-related signals, the reduction and spatial extent of suppression can be difficult to calibrate. In addition, chronic optogenetic manipulation can itself induce plasticity in target neurons ^49,50^ that could alter serotonin dynamics outside of the stimulation period. Instead, we locally lesioned serotonin fibers by injecting 5,7-dihydroxytryptamine (DHT) into S1BF (Figure 7A) ^51,52^. This method had the further advantage of isolating the effects of serotonin in somatosensory cortex, since serotonergic neurons project broadly across the neocortex or subcortical areas ^53^ and global suppression or lesioning could have cascading downstream effects. Pre-treatment with desipramine was used to block the toxin uptake into noradrenergic terminals (Figure S6) ^52^. Serotonin fiber depletion was nearly complete, with only a few individual fibers remaining in some sections (Figure 7B and 7C). The reduction in serotonergic fibers was confined to a ∼1 mm radius around the injection site, and fibers remained intact in the adjacent motor cortex and underlying striatum. Local serotonergic lesioning was not sufficient to restore learning in animals trained with AR-SAT (Figure 7D–7G and S7).

**Figure 7.**
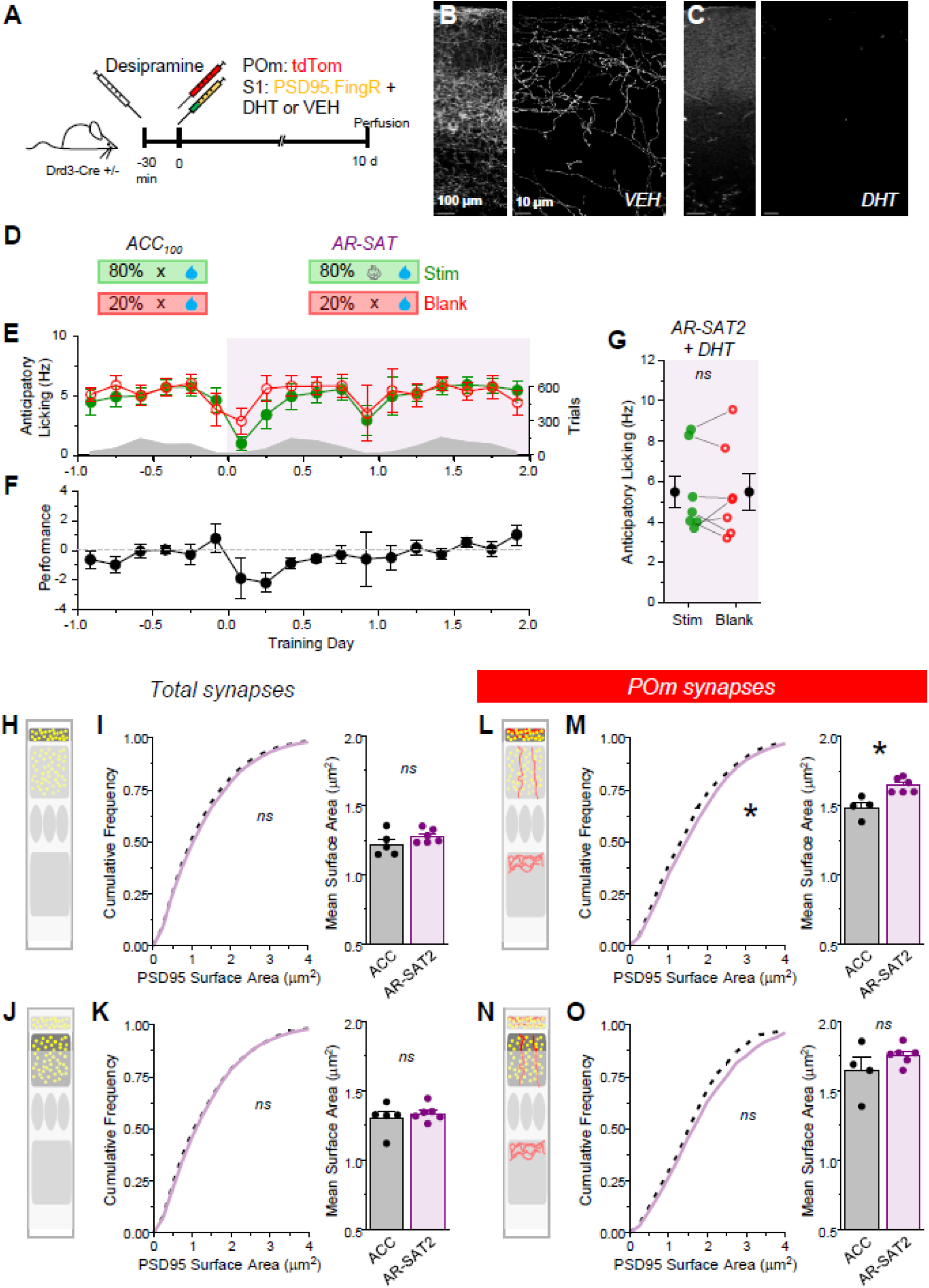
Serotonin depletion in S1BF restores thalamocortical plasticity after addition of uncued rewards. (A) Injection scheme for serotonergic fiber depletion with 5,7-DHT (with desipramine to protect noradrenergic fibers), combined with thalamocortical and PSD95 synapse labeling. (B) *Left*, Anti-SERT staining in S1BF of a vehicle-injected (VEH) mouse showing dense serotonergic innervation. *Right*, zoom of L1–2 showing higher fiber density in L1. (C) As in (B), but for 5,7-DHT-injected (DHT) showing elimination of serotonin fibers in S1BF. (D) Stimulus and reward contingencies during ACC and AR-SAT. (E–G) Behavior of DHT-injected mice, as in Figures 5B–5D; pink shading, serotonin-depleted AR-SAT. Anticipatory licking to the stimulus did not increase despite serotonin depletion. *N* = 7 mice. (H and I) Total PSD95 puncta analysis in L1 from DHT-injected mice (H) Schematic of analysis location in S1BF. (I) Puncta size for serotonin-depleted mice, ACC *vs* AR-SAT2: cumulative distribution histograms (*left*) and per-animal means (*right*). *N* = 5 (ACC) and 6 (AR-SAT2) mice; *n* = 5,000 and 6,000 synapses respectively (1,000 synapses subsampled per mouse). (J and K) As in (H and I), but for total PSD95 puncta analysis in L2. *N* = 5 (ACC) and 6 (AR-SAT2) mice; *n* = 5,000 and 6,000 synapses respectively (1,000 synapses subsampled per mouse). (L and M) POm-aligned PSD95 puncta analysis in L1, as in (H and I). *N* = 4 (ACC; POm labeling absent in one mouse) and 6 (AR-SAT2) mice; *n* = 2,000 and 3,000 synapses respectively (500 synapses subsampled per mouse); \**p* = 0.029, permutation test; \**p* = 0.005, unpaired t-test. (N and O) POm-aligned PSD95 puncta analysis in L2, as in (J and K). *N* = 4 (ACC) and 6 (AR-SAT2) mice; *n* = 200 and 300 synapses respectively (50 synapses subsampled per mouse). Data are mean ± SEM; (G) also shows individual animals. Except in (M), no differences were significant (permutation tests for distributions, unpaired t-tests for bar graphs; *ns*). See also Figures S6–S8.

L1 synapses from serotonin-depleted mice were not significantly changed from ACC controls, indicating that basal levels of serotonin without training do not influence synapse size (Figure S8A–S8D). To determine whether serotonin signaling was involved in suppressing thalamocortical plasticity during AR-SAT, we compared the size of all PSD95-labeled synapses in L1 and L2 of serotonin-depleted mice with and without training. Similar to AR-SAT without serotonin fiber depletion, analysis of all puncta showed no size shift between depleted mice trained for 2 days of AR-SAT vs ACC controls (Figure 7H–7K; L1 total synapses: ACC+DHT 1.221 ± 0.039 *vs* AR-SAT2+DHT 1.278 ± 0.021 μm^2^; unpaired *t*(9) = −1.364, *p* = 0.206; L2 total synapses: ACC+DHT 1.305 ± 0.049 *vs* AR-SAT2+DHT 1.339 ± 0.025 μm^2^; unpaired *t*(9) = - 0.662, *p* = 0.524).

In contrast, local serotonin depletion was sufficient to restore thalamocortical plasticity at POm-aligned PSD95 puncta in L1. Synapse size increased by an across-animal average of 10.5% compared to ACC controls (Figure 7L and 7M; L1 POm synapses: ACC+DHT 1.488 ± 0.038 *vs* AR-SAT2+DHT 1.645 ± 0.022 μm^2^; unpaired *t*(8) = −3.876, *p* = 0.0047). Thalamocortical synapses in L1 were not changed by serotonin depletion in control mice, again indicating that basal levels of serotonin in the absence of training do not depress synapse size (Figure S8E–8H). These changes were not detected in L2, possibly due to the low number of POm-aligned synapses in this layer (Figure 7N and 7O; L2 POm synapses: ACC+DHT 1.645 ± 0.097 *vs* AR-SAT2+DHT 1.757 ± 0.029 μm^2^, unpaired *t*(8) = −1.323, *p* = 0.222). Thus, serotonin associated with AR-SAT has input- and target-specific effects on plasticity induced by stimulus-reward coupling, selectively suppressing POm synaptic potentiation at the L1 dendrites of L2/3 Pyr neurons.

## DISCUSSION

We combined high-throughput training of freely-moving animals with quantitative input- and target-specific synapse analysis to track synaptic plasticity onto L2/3 Pyr neurons under different stimulus-reward contingencies. We find that thalamocortical synapse size in L1 is selectively increased during SAT, where stimuli and rewards are perfectly associated, but not during PSE, where stimulus-reward coupling is scrambled. Systematic investigation of how stimulus-only and reward-only trial types can influence learning behavior identified a specific role for reward-only trials in interrupting both learning and thalamocortical synaptic strengthening, effects that were independent. DRN fiber photometry results suggested that serotonin release during reward-only trials might be responsible for preventing thalamocortical plasticity. Indeed, local depletion of serotonin fibers from S1BF restored thalamocortical plasticity despite the presence of reward-only trials in AR-SAT (synaptic changes are summarized in Figure S9). These data reveal an unexpected link between synaptic plasticity, serotonergic neuromodulation, and the rejection of unreliable sensory cues during a form of Pavlovian learning.

### Thalamocortical synapse detection and plasticity

HO-thalamus is important for learning and these thalamocortical synapses undergo synaptic plasticity during association learning ^15,18,19,21,23^. We used the anatomical plasticity of thalamocortical synapses in superficial layers of primary sensory cortex to evaluate the effects of different stimulus-reward contingencies, taking advantage of a genetically-encoded PSD95-intrabody to facilitate high-throughput analysis of input- and target-specific synapses across large numbers of experimental groups.

To reduce potential error introduced by labeling, imaging, and analytical parameters, we compared PSD95 puncta size changes across inputs and layers within each tissue specimen. The detection of synaptic strengthening specifically at thalamocortical synapses in L1, without significant changes in total synapse size in L1 or L2, demonstrates the sensitivity and specificity of our anatomical approach.

SAT-associated plasticity at L1 thalamocortical synapses was highly specific to the apical dendrites of L2/3 Pyr neurons, as thalamocortical inputs to the apical dendrites of L5 Pyr neurons did not show detectable changes in size during the same period ^19^. Although the Drd3-Cre transgenic line used here labeled the majority of L2/3 Pyr neurons, most dendrites in L1 arise from L2 Pyr neurons ^54^; thus, it is likely that plasticity may be selectively engaged in this population. Importantly, L2 Pyr neurons show greater plasticity of feedforward inputs than L3 neurons, and a reduction in both SST and PV inhibition during the early stages of SAT ^24,55,56^.

### Serotonin and learning

The serotonergic system projects broadly across distributed brain areas, and has been linked to diverse cognitive variables including uncertainty, reward, patience, and salience that may help animals encode the value of a stimulus for predicting outcomes in an uncertain environment ^57^. Serotonin, particularly in frontal areas, is critical for behavioral adaptation to changing stimulus-reward contingencies during reversal learning ^45,58,59^. How are uncued rewards related to “uncertainty”? We hypothesize that uncued rewards may indicate the violation of some developing internal model (such as a stimulus predicting a reward outcome) ^60^, which is itself a signal to learn that a cue is unreliable.

Our experiments indicate that serotonin depletion in S1BF is not sufficient to restore anticipatory licking to a cue that does not uniquely predict reward outcome. Why might this be the case? Because serotonergic fibers project broadly across the neocortex and subcortical regions, the reward-related serotonin signal is unlikely to act selectively on somatosensory cortex. Indeed, reward-only trials are by definition not coupled to a predictive sensory stimulus. Thus, information about stimulus omission and reward-only trials is likely to be encoded by diverse brain areas outside S1BF, and local depletion may not be sufficient to interrupt these processes. It is likely that learning drives plasticity in multiple brain regions important for behavioral change that were not investigated in this targeted analysis.

If serotonin during reward-only trials prevents thalamocortical plasticity, what protects plasticity at thalamocortical synapses from *stimulus*-associated serotonin release, as we and others have observed ^41^? We identified differences in both the timing and relative amplitude of the serotonin signal during reward-only trials, where a burst of DRN activity might initiate biochemical events distinct from those triggered by the slower ramping signal during stimulus-reward trials. Stimulus-related activity in S1BF may insulate thalamocortical synapses from serotonin-related effects either directly, or indirectly through the activation of other stimulus-associated neuromodulators.

Comparison of both total and thalamocortical synapses in our dataset indicates that serotonin depletion without training had no effect on synapse size (Figure S8). Thus, serotonin fluctuations outside the task context are not sufficient to influence thalamocortical synapse strength. It is of interest to note that serotonergic activity shows high-amplitude transients throughout our recording sessions, even outside of trials (as also reported in multiple prior studies ^30,41,57^). How synapses are protected from the depressing effects of these fluctuations remains unknown.

### Direct *versus* indirect effects of serotonin

Serotonin could affect thalamocortical synaptic plasticity through multiple direct and indirect pathways. Serotonin can enhance some forms of intracortical inhibition through both 5-HT3 and 5-HT2 receptors ^48,61^, with both layer- and cell-type-specific effects. Postsynaptic 5-HT2c receptors in L2/3 Pyr neurons can facilitate synaptic depression ^9^; however, their presence at thalamocortical synapses in L1 has not been demonstrated. Serotonin can both potentiate and depress neurotransmitter release ^62,63^, and astrocytes also express multiple serotonin receptor subtypes ^64,65^. Serotonin can also modulate thalamic activity ^64,66,67^. Although the local depletion of serotonin in somatosensory cortex in our experiments suggests that serotonin acting in the thalamus itself is not critical, primary sensory cortex sends descending projections to higher-order thalamus, so neocortical effects of serotonin might indirectly influence synaptic plasticity by changing corticothalamic drive ^17,68,69^. Although our study does not resolve the precise circuit and molecular basis for serotonergic regulation of stimulus- and reward driven plasticity, it lays a foundation for future studies to investigate how real-world experience engages local serotonin signaling during causal inference.

### Balancing potentiation and depression at thalamocortical synapses

Remarkably, a small number of reward-only trials was sufficient to prevent both learning and thalamocortical plasticity, indicating that the mouse brain is exceedingly sensitive in assessing the validity of candidate causes. How can this small fraction of trials have such a potent effect? One possibility is that each stimulus-reward pairing produces an incremental increase in thalamocortical synaptic strength that reward-only trials then undo. Our data do not support this. First, we did not detect even a trend toward increased synaptic strength at POm inputs onto L2/3 Pyr neurons using either electrophysiological ^19^ or anatomical methods (Figure 2 and S9) at SAT1, when animals had completed hundreds of trials. Plasticity in sensory cortex can be initiated prior to behavioral change, and some circuit alterations may be transient as animals develop task expertise ^20,24,27,70^ (but see ^14,71^). However, we found no correlation between anticipatory licking performance and thalamocortical synaptic plasticity (Figure S4). The circuit mechanisms by which uncued rewards influence synaptic plasticity, sensory perception, and learning remain of great interest.

### Conclusion

Our data reveal an unexpected connection between stimulus-reward contingencies, animal behavior, neuromodulation, and synaptic plasticity. Although there has been great interest in neuromodulation during learning, these studies have mainly provided correlative evidence for context-specific neuromodulator activity ^32,39,41,72,73^. The downstream effects of these neuromodulators remain poorly understood. We find that serotonergic input to S1BF is required for the suppression of synaptic plasticity in the presence of uncued rewards, despite repeated stimulus-reward pairing. Serotonin may thus play a critical role in developing causality inference under ambiguous conditions, as are frequently encountered in the real world.

## Resource Availability

### Lead contact

• Requests for further information and resources should be directed to and will be fulfilled by the lead contact, Alison L Barth

### Materials availability

• This study did not generate new unique reagents.

### Data and code availability

• All data reported in this paper will be shared by the lead contact upon request.

• All original code has been deposited at Github and will be publicly available as of the date of publication.

• Any additional information required to reanalyze the data reported in this paper is available from the lead contact upon request.

## Acknowledgements

Special thanks to Rachel Bouchard and Joanne Steinmiller for expert animal care; Sophia Rose, Jonathan D. Kline, and Arya Lal for technical assistance; and Ashley Brown and Andreas Pfenning for help with manufacturing the DIO-PSD95.FingR virus. This project was supported by NIH T32 GM142630 (KO), NIH R35 NS132213 (AHG), NIH RF1 MH129267 (ALB and YZ), NIH R21 MH123906-01 (ALB and YZ) and NIH R01 NS147337 (ALB).

## Author contributions

Conceptualization – AR, ALB; Data curation – AR, KO, ALB; Formal analysis – AR, KO; Funding Acquisition – KO, YZ, AHG, ALB; Investigation – AR, QL, JAC, KO, JWH, RX; Methodology – AR, JAC, RX; Resources – YZ, AHG, ALB; Software – AR, KO; Supervision – AR, ALB; Validation – AR, QL, JAC, JWH; Visualization – AR, ALB, KO; Writing – original draft – AR, ALB; Writing – review & editing – AR, QL, JAC, KO, JWH, RX, YZ, AHG, ALB.

## Declaration of generative AI and AI-assisted technologies in the manuscript preparation process

During the preparation of this work, the author(s) used Claude (Opus 5.5) and Deepseek (DeepSeek-V4.1-Flash) in order to write custom scripts for behavioral and statistical analyses in Matlab and Python. After using these tools, the authors reviewed and edited the content as needed and take full responsibility for the content of the published article.

## STAR METHODS

### Key Resources

| **REAGENT or RESOURCE** | **SOURCE** | **IDENTIFIER** |
|---|---|---|
| **Antibodies** |  |  |
| Rabbit anti-SERT | Synaptic Systems | #340008 |
| Guinea pig anti-NET | Synaptic Systems | #260308 |
| Chicken Anti-GFP | Abcam | #ab13970 |
| Goat Anti-RFP | Rockland | #200-101-379 |
| Donkey-anti-rabbit CF640R | Biotium | #20178 |
| Donkey anti-guinea pig CF405S | Sigma-Aldrich | #SAB4600231 |
| Goat anti-chicken Alexa Fluor 488 | Jackson | #103-007-008 |
| Donkey anti-goat Alexa Fluor 488 | Jackson | #705-167-003 |
| **Bacterial and virus strains** |  |  |
| AAV.PHP-ZFN-hSyn-DIO-PSD95-FingR-Citrine-CCR5TC | Manufactured in-house | Addgene #213398; RRID: Addgene_213398 |
| AAV2-CAG-tdTomato | Addgene | Addgene #59462-AAV2; RRID:Addgene_59462 |
| AAV1-hSyn-DIO-eCFP | Penn Vector Core | NA |
| AAV1-DIO-GCaMP8s | Addgene | Addgene #162377-AAV1; RRID:Addgene_162377 |
| **Chemicals** |  |  |
| Paraformaldehyde | Sigma-Aldrich | #441244 |
| 10X PBS | Alfa Aesar | #J62036 |
| Triton X-100 | Sigma-Aldrich | #T8787 |
| Sucrose | Sigma-Aldrich | #S0389 |
| Donkey serum | Sigma-Aldrich | #D9663 |
| 5,7-dihyrdroxytryptamine hydrobromide (DHT) | Chemodex | #H0026 |
| Ascorbic acid | Sigma-Aldrich | #A5960 |
| Desipramine hydrochloride | Tocris | #3067 |
| *Expansion reagents* |  |  |
| N,N-Dimethylacrylamide (DMAA) | Sigma-Aldrich | #2680-03-7 |
| Sodium acrylate (SA) | AstaTech | #H10710 |
| Acrylamide (AA) | Sigma-Aldrich | #A8887-500G |
| Bis-acrylamide (Bis) | Sigma-Aldrich | #1108970100 |
| Sodium chloride | Sigma-Aldrich | #S9888-500G |
| 4-hydroxy-TEMPO or 4-hydroxy-2,2,6,6-tetramethylpiperidin-1-oxyl (4HT) | Sigma-Aldrich | #8401300025 |
| TEMED | Sigma-Aldrich | #T9281-50ML |
| Potassium persulfate (KPS) | Sigma-Aldrich | #379824-5G |
| Proteinase K | New England Biolabs | #P8107S |
| 4′,6-diamidino-2-phenylindole (DAPI) | Thermo Scientific | #62248 |
| 2X Saline-Sodium Citrate (SSC) buffer | Invitrogen | #AM9763 |
| Agarose | Sigma-Aldrich | #A9539 |
| Tween-20 | Sigma-Aldrich | #P1379-25ML |
| Isospire (isoflurane) | Dechra | https://www.dechra-us.com/our-products/us/companion-animal/dog/prescription/isospire-isoflurane-inhalation-anesthetic |
| C&B Metabond | Parkell | #S380 |
| Ketofen (ketoprofen) | Zoetis | https://www.zoetisus.com/products/equine/ketofen |
| Vectashield Plus antifade mounting media | Vector Laboratories | #H-1900 |
| **Experimental models: Organisms/strains** |  |  |
| Mouse: Drd3-Cre (Tg(Drd3-cre)KI196Gsat/Mmucd ) | MMRRC | #034610-UCD; RRID: MMRRC_034610-UCD |
| Mouse: SERT-Cre (B6.129(Cg)-Slc6a4<sup>tm1(cre)Xz</sup>/J | Jackson Laboratory | #014554; RRID: IMSR_JAX:014554 |
| Mouse: C57BL/6J | Jackson Laboratory | #000664-JAX; RRID: IMSR_JAX:000664 |
| **Software and algorithms** |  |  |
| Zen | Zeiss | https://www.zeiss.com/microscopy/en/products/software/zeiss-zen.html |
| Imaris 9.9.1 | Oxford Instruments | RRID:SCR_014212; https://imaris.oxinst.com/packages |
| OriginPro 2022 | Origin Lab | RRID:SCR_007370; https://www.originlab.com/index.aspx?go=PRODUCTS/Origin |
| NIS-Elements AR v5.21.03 (64-bit) | Nikon Instruments | RRID:SCR_027181; https://industry.nikon.com/en-aom/resource-centre/software/ |
| Synapse v98 (build 51891) | Tucker-Davis Technologies | RRID:SCR_003666; https://www.tdt.com/support/downloads/ |
| Matlab R2026a | Mathworks | RRID:SCR_001622; https://www.mathworks.com/products/matlab.html |
| Python 3.1.1.4 | Python software Foundation | RRID:SCR_008394; https://www.python.org/ |
| Cage training codes | Arduino IDE | Written in-house; https://github.com/Barth-Neuroscience-Lab/SAT-codes-for-different-contingencies |
| Training data analysis codes | Matlab | Written in-house |
| Permutation analysis for K-S tests | Matlab | Written in-house with the aid of Claude, Opus 5.5 (Anthropic; https://www.claude.ai); https://github.com/Barth-Neuroscience-Lab/Synaptic-CDH-analysis |
| Linear mixed effects model | Matlab | Written in-house with the aid of Claude, Opus 5.5 (Anthropic; https://www.claude.ai); https://github.com/Barth-Neuroscience-Lab/Linear-mixed-effects-model |
| Fiber photometry analysis | Python | Written in-house with the aid of Deepseek, DeepSeek-V4.1-Flash (Deepseek; https://www.deepseek.com/en/); https://github.com/Koberry1999/Photometry-Analyses |

## EXPERIMENTAL MODEL AND STUDY PARTICIPANT DETAILS

Experimental procedures were conducted in accordance with NIH guidelines and approved by the Institutional Animal Care and Use Committee at Carnegie Mellon University. Both male and female mice were used for all analyses. Drd3-Cre transgenic mice (heterozygous males and females maintained in a C57Bl/6J mixed background; #034610-UCD; MMRRC) were used for PSD95.FingR-Citrine based thalamocortical synapse analysis and behavioral data collection for SAT, PSE, and AR-SAT paradigms. A major fraction of L2/3 pyramidal neurons are labeled in this strain ^74^. For the probabilistic version of SAT with either stimulus- or reward-alone contingencies, mouse behavior was collected from a mix of Drd3-Cre heterozygous and wild-type littermates, and C57BL/6J mice of both sexes between the ages of P30-P45. Heterozygous SERT-Cre mice (#014554; Jackson laboratory, Bar Harbor, ME) of both sexes, maintained in a C57BL/6J mixed background and aged between 3–7 months, were used for fiber photometry experiments.

## METHOD DETAILS

### Reagents

All chemicals were purchased from Sigma-Aldrich (St Louis, MO) unless indicated otherwise.

### Stereotaxic surgeries

For PSD95.FingR labeling, ∼250 nL of a 1:5 mixture of AAV.PHP-ZFN-hSyn-DIO-PSD95-FingR-Citrine-CCR5TC virus in 1X PBS ^29,75^; titer 4.19 × 10^13^ vg/mL; hereafter the PSD95-FingR virus) was injected into left barrel cortex (from bregma: ML = +3, AP = −0.9, DV = −0.3 mm from pial surface). To label thalamocortical axons, ∼420 nL of AAV2-CAG-tdTomato (titer ∼4.4 × 10^12^ vg/mL) into left posterior medial nucleus of the thalamus (POm; from bregma: ML = +1.05, AP = −1.8, DV = −3.3 mm from pia) of isoflurane anesthetized Drd3-Cre mice (Figure 2). Injections were made through two separate craniotomies using a Nanoject II (Drummond Scientific Company; Broomall, PA) for cortex, and a Hamilton-syringe injector (Stoelting Co.; Wood Dale, IL) for POm. In initial experiments, AAV1-hSyn-DIO-eCFP virus (titer ∼4.2 × 10^12^ gc/mL) was mixed with PSD95-FingR virus to visualize cell bodies of Drd3-Cre positive neurons. Stereotaxic surgeries were performed in mice at age P19-P26. All animals received *s.c.* Ketoprofen analgesia post-operatively. After 3–7 days of recovery, animals then underwent automated sensory association training (SAT) for 3–7 days, timed so that training ended 9–10 days after viral transduction, and were perfused immediately afterward (P29–36). Naïve (untrained) mice were housed singly in their home cages for 10 days after virus injection and then perfused (P32–P33).

For serotonergic lesions, Drd3-Cre mice aged P23–P42 received desipramine hydrochloride (25 mg/kg s.c.; 2.5 mg/mL free base in physiological saline) ∼30 min before intracortical 5,7-dihyrdroxytryptamine hydrobromide (DHT) administration, to block DHT uptake by noradrenergic axons. DHT (0.6 μg; 5 mg/mL free base in vehicle) was loaded into a Hamilton-syringe injector back-filled with PSD95-FingR virus. DHT was injected near the L4-L5 boundary (DV = −0.5 mm from pial surface) and the needle was then retracted to DV = −0.3 mm for virus injection. Vehicle-control animals received 120 nL of 0.2% ascorbate in physiological saline instead of DHT. Mice were trained and perfused on day 10 post-surgery.

For fiber photometry experiments, a small craniotomy was drilled above the DRN in SERT-Cre mice (aged P100-P200) and a total of 300 nL of AAV1-DIO-GCaMP8s (Addgene; 162377-AAV1; titer 7 × 10¹² vg/mL) was injected at two depths to label serotonin neurons (from bregma: ML = +0, AP = −4.3, DV = −3.1/−3.2 mm from pia) using a glass injection pipette. After letting the virus diffuse for 5–10 min, the pipette was withdrawn. Immediately afterward, a custom optic fiber cannula (400 μm core diameter, 0.5 NA, 3.5 mm length; #R-FOC-L400C-50NA; RWD Life Science Co. Ltd., Shenzhen, China) housed in a 1.24 mm OD ceramic ferrule was implanted through the same craniotomy, with the bottom of the ferrule flush against the skull, and secured with dental cement (C&B Metabond; Parkell Inc.; Edgewood, NY). Mice recovered for at least 3 weeks to allow robust expression of the calcium sensor. Fiber-implanted mice were then tested for signal strength on the photometry setup, and only those showing clear Ca^2+^-transients while freely-moving in an open field were trained.

### Automated animal training

Sensory learning was induced with an automated home-cage system that pairs whisker stimulation with a water reward, as described previously ^19,33^. After 2 days of acclimation in the modified home-cage setup without any conditioned stimulus, sensory training began under one of several stimulus-reward contingencies in separate cohorts of mice.

In the sensory association training (SAT) paradigm, mice freely initiated trials by nose-poking at a recessed water port, breaking an infrared beam. On 80% of trials, the nose poke triggered trial a random delay (0.2–0.8 s), a gentle air-puff stimulus (∼6 psi, 0.5 s) was delivered to the right facial vibrissae. A water reward (∼5–10 μL) was delivered at the lick-port 0.5 s after stimulus offset, followed by an ∼1 s time-out. The remaining 20% of trials (blank trials) had the same structure but no air-puff or water. Trial types were presented in random order, and animals underwent training for 1–5 days. Age-matched control animals (ACC) spent the same total time in the cage (3–7 days) under the same trial structure but without the conditioned air-puff stimulus, receiving water on 80% of trials.

In PSE, 80% of trials triggered an air-puff but only half of these were rewarded; half of the blank trials (10% of all trials) were also rewarded. To maintain water delivery frequency between ACC and PSE, controls for this group received water on 50% of the trials.

To test how stimulus-only and reward-only trials affect association learning in SAT (Figure 4), data from combination of mouse genotypes including Drd3-Cre heterozygous, Drd3-Cre wild-type littermates and C57BL/6J were pooled. The experiments were conducted on animals with a starting age of P25-P48 with training ending 7-9 days later.

Effects of reward-only trials on synaptic plasticity were assessed with AR-SAT trained mice, which received water on every trial, with the air-puff preceding water on 80% of trials. ACC control mice received water on every trial. The air-puff did not predict reward outcome in either PSE or AR-SAT.

Behavioral performance was calculated as the difference in anticipatory lick rates (0.7–1 s following trial onset) for stimulus trials *vs* no-stimulus trials (Lick frequency_Stimulus_− Lick frequency_No-Stimulus_; L_Stimulus_ − L_No-Stimulus_ ^19,24^. Mean anticipatory lick rates for each animal were calculated in 4 h bins across each 24 h period (12:00 pm–11:59 am) throughout acclimation and SAT periods. Only bins having > 10 total trials and that included both trial types were used for calculations. To correlate synaptic size with anticipatory licking, performance was also calculated for the last 20% of trials of the last training day (Figure S4).

### Tissue processing and histology

At midday after the end of SAT or extended ACC or home-cage housing, mice were deeply anesthetized with isoflurane and transcardially perfused using ∼20 mL 1X PBS (pH 7.4) followed by ∼20 mL 4% paraformaldehyde in 1X PBS (PFA; pH 7.4). Brains were post-fixed overnight in 4% PFA at 4°C, and then transferred to 30% sucrose in 1X PBS. After osmotic equilibration, ∼40 μm-thick free-floating sections were cut on a freezing-microtome (Leica Biosystems; Wetzlar, Germany), and collected in 1X PB. Sections in which POm axon terminals overlapped PSD95-FingR labeled target cells in L1 of the S1BF were mounted on slides for confocal imaging.

### Immunostaining and analysis

Immunostaining for serotonergic and noradrenergic fibers was carried out for a subset of tissue specimens. Sections were blocked for 2 h (5% donkey serum, 0.5% Triton X-100, and 1X PBS), and then incubated for ∼40 h at 4°C with guinea-pig anti-NET (1: 500) and rabbit anti-SERT (1:500) primary antibodies diluted in blocking solution. Sections were rinsed five times with 1X PBS for 8 min each, and incubated with anti-guinea pig CF405S (1:500) and anti-rabbit CF640R secondary antibodies (1:500) diluted in 1X PBS.

### Image acquisition

Sections were imaged on an LSM 880 AxioObserver confocal microscope (Carl Zeiss; Oberkochen, Germany) with a 63x oil-immersion objective (Plan-Apochromat, NA 1.40, Oil) and the pinhole set to 1.0 Airy disk unit for all channels. Image size was 1024 × 1024 pixels, and the zoom factor was set at 0.9x with a 0.3 µm z-step size, giving voxels of 0.146 × 0.146 × 0.3 µm (x, y, and z). Resultant image stacks were typically 149.5 × 149.5 × ≤ 32 μm. Optimal laser intensities and gains for each channel were set independently to avoid pixel under-or over-saturation in the field of view (FOV). Images were stored in .czi format.

For PSD95-FingR analysis, FOVs centered on L1 and superficial L2 of the S1BF were captured, using the pia and tdTomato-labeled POm axons as guides. Channel settings were: CFP/CF405S (excitation wavelength 405 nm; emission range 435–514 nm), Citrine (excitation 514 nm; emission 518–553 nm), tdTomato (excitation 561 nm; emission 562–620 nm), and CF640R (excitation 633 nm; emission 635–695 nm).

### Digital reconstruction

All analyses were performed in Imaris x64 software with the Filament Tracer plug-in (version 9.9.1; Bitplane; Zurich, Switzerland), using a pipeline similar to that of ^20^ with minor differences. Because viral PSD95-FingR labeling was very dense, synapses could not readily be assigned to individual dendritic arbors. As the DIO expression system restricted labeling primarily to L2/3 Pyr cells, we instead performed a region-based analysis (puncta pooled from multiple Pyr neurons) in FOVs centered on L1–2 in S1BF, each being a confocal image stack spanning ∼0–145 μm from pia. Analysis thresholds were set using PSD95-FingR puncta and boutons in L1a (∼0–45 μm from pia; ROI), because POm preferentially innervates the upper half of L1; for simplicity, we refer to ^76^ this sublayer as L1 throughout.

The entire image was gain-adjusted to visualize synaptic PSD95-FingR puncta by adjusting background pixels to near black, delineating puncta borders and reducing pixel noise. Puncta were reconstructed as surface objects with the Imaris 3D watershed algorithm (“Surfaces” tool), capturing maximal PSD95 punctate signal without including background voxels. The expected object size was set to 0.4 µm (background-corrected with contour smoothing; surface grain size = 0.146 µm), based on median PSD size of ∼0.3–0.5 estimated by electron microscopy (EM; ^77^), and the average PSD95 puncta diameter in our optical sections. Fused 3D-objects (puncta too close to separate by the mask) were split using seed points marking individual puncta, with the quality filter set to five a mean object size of 0.4 µm. Objects ≥ 3 voxels (≥ 0.438 µm if voxels are arranged linearly in x–y) were retained as total PSD95 synapses within the L1 sub-ROI.

POm axons in the same ROI were reconstructed from tdTomato-labeled fluorescence using a similar strategy. After gain-adjustment as above, boutons were reconstructed with the “Surfaces” tool with expected background-corrected mask size (with contour smoothing; surface grain size = 0.146 µm) set to 0.5 µm based on earlier EM measurements ^78^ and average sizes of boutons measured in our optical sections). Watershed masks were split with the “quality” filter set at 0.5 µm and filtered for objects ≥ 3 voxels. To compensate for the drop-off in red fluorescence with increasing Z-depth, bouton reconstruction settings were adjusted separately at two depths of the stack, and the reconstructions combined. PSD95-FingR puncta ≤ 0.15 µm (edge to edge) from reconstructed POm boutons, identified using the Imaris “distance threshold” plug-in were considered to be “touching”, and were classified as POm-assigned PSD95 puncta.

For L2 analysis, the sub-ROI was shifted to L2 within the same FOV (∼95–145 μm from pia). L1–2 boundary could be identified by the somewhat abrupt appearance of PSD95-FingR filled L2 Pyr somata. L2 puncta were reconstructed using the same thresholds and settings as the L1 sub-ROI of that FOV. Because the autoregulatory zinc finger motif of PSD95-FingR also labels somata with Citrine ^29^, somata were rendered with the “Surfaces” tool using absolute intensity and contour smoothing (surface grain size = 0.2 µm), and only synaptic puncta ≥ 0.5 μm(edge to edge) from somata were retained. L2 receives little POm innervation; the few POm boutons present were also reconstructed with the L1 settings, and total and POm-assigned puncta were identified. Keeping settings identical between L1 and L2 sub-ROIs provided a within-image control: whereas POm-assigned puncta in L1 differed in size across training conditions, the small fraction of POm-assigned puncta in L2 did not, indicating that imaging and analysis settings did not drive the group-level size differences.

### Image analysis

Reconstruction thresholds between FOVs or experimental groups were analyzed in batches and blind to experimental conditions. Size and intensity measurements of both pre-synaptic and postsynaptic puncta showed wide variation within and across animals due to varying expression and/or transduction of viral copies, tissue processing and age, and can be dependent on imaging and analytical threshold settings.

The POm assignment distance threshold of ≤ 0.15 µm was chosen because it is close to the diffraction limit for our imaging parameters, and setting a distance threshold less than this value did not change mean puncta size significantly. Because the true distance between pre- and postsynaptic elements across the synaptic cleft is ∼20-30 nm, these puncta do include false-positive assignments (see Expansion microscopy and False-positive analysis sections). As a distance-threshold internal control, we also assessed POm-adjacent PSD95-FingR puncta, defined as puncta near but not touching POm boutons (within 0.5–1 μm, but ≥ 0.15 µm edge-edge distance). Each sub-ROI from an animal yielded thousands of synaptic measurements. Puncta size, measured as the surface area of each reconstructed punctum (μm^2^), was used as a proxy for synaptic strength to assess plasticity.

### Expansion microscopy

Pre-expansion images of unstained S1BF were acquired at 4x and 60x from sections of a Drd3-Cre mouse labeled with PSD95-FingR in S1 and tdTomato in POm, for later alignment with post-expansion images. These sections were then expanded using a modified Magnify protocol ^79^. Briefly, sections were incubated for 30 min at 4 °C in modified MAGNIFY monomer solution (4% v/v DMAA, 34% SA, 10% AA, 0.005% Bis, 1% NaCl and 1X PBS) with modified gelling solution (0.125% KPS, 0.001% 4HT, 0.1% v/v TEMED, and 0.1% v/s methacrolein) to allow the monomer solution to diffuse into the tissue, and then gelled overnight in a humidified container at 37 °C. All percentages are w/v unless indicated otherwise. Gelled samples were digested with 1 U/mL proteinase K (New England Biolabs) in a digestion buffer (50 mM Tris [pH 8.0], 25 mM EDTA, 0.5% Triton X-100 and 0.8 M NaCl) for 1 h at 37 °C, or until digestion was complete, judged by the gel becoming transparent, detaching from the glass slide, and lying flat without bending or twisting. Digested samples were washed three times with 1X PBS buffer for 10 min each at room temperature.

Samples were then stained with anti-GFP (Abcam #ab13970) and anti-RFP (Rockland #200-101-379) in 2X SSCT buffer (2X SSC buffer containing 0.2% Tween-20) overnight with gentle shaking. After washing the sections with 1X PBS thrice for 10 min each at room temperature, the samples were incubated in staining buffer containing suitable secondary antibodies diluted to approximately 1 µg/mL together with DAPI (1:500 dilution) for 2 h at room temperature. After three further 10 min washes in 1X PBS, samples were mounted in an imaging well or on a glass slide by using a mounting medium containing 0.4% agarose in 60% sucrose with 1X PBS.

Imaging was performed on a Nikon Eclipse Ti2 epifluorescence microscope equipped with a CSU-W1 spinning disk confocal module and an Andor v4.2 Zyla sCMOS camera. The system was controlled by NIS-Elements AR v5.21.03 (64-bit; Nikon Instruments, Melville, NY). Images were taken using the following Nikon objectives: CFI Plan Apo Lambda 4x objective (0.2 NA), and a CFI Plan Apo VC 60XC water-immersion objective (1.2 NA). The S1BF region imaged before expansion was relocated using the pre-expansion 4x and 60x images as guides. The imaging settings were - DAPI (75 % power at 200 ms exposure), green (75% power at 200 ms exposure), red channel (75% power at 300 ms exposure). The expansion factor was measured by comparing sizes of defined landmarks in both pre- and post-expansion images. The average expansion factor obtained was ∼2.8×.

### False-positive analysis

POm boutons and PSD95-FingR puncta were reconstructed in Imaris as described above in both pre- and post-expansion 60x images, using the same ≤ 0.15 μm threshold for POm assignment. With an expansion factor of ∼2.8×, 0.15 μm post-expansion corresponds to ≤0.053 μm pre-expansion, close to the theoretical 30–50 nm between the inner membrane edges of presynaptic boutons and postsynaptic spines. POm-assigned puncta in pre-expansion images that are retained in the post-expansion reconstructions are therefore highly likely to be true thalamocortical contacts. Multiple POm axon segments (∼20–50 μm in length pre-expansion) from two different ROIs in L1 from one animal were aligned between pre- and post-expansion images, and the fraction of pre-expansion POm-assigned puncta that remained POm-assigned after expansion was used to estimate our false-positive assignment rate (Figure S2).

### AR-SAT training with the fiber photometry setup

Fiber-implanted mice were trained in a modified SAT cage that accommodated the fiber patch cord (Thor Labs; MAF2L1): the cage had no lid and an ∼2 cm-wide slit running along the top of the stimulus chamber, allowing the tethered patch cord to move freely move as the animal explored. TTL signals marking trial events (IR beam break; air-puff solenoid onset on stimulus trials; sham solenoid onset on no-stimulus trials; water solenoid onset at reward delivery on both trial types) were relayed from the Arduino board controlling the cage to the photometry software, to align calcium signals with trial events.

After GCaMP8s expression was confirmed, mice were habituated to being tethered in the training cage for one 20 min session. If a mouse did not initiate a trial during habituation, water was manually ejected from the lick-port to demonstrate water access. Mice were then returned to their home cages and water-restricted to ensure participation in daily 1 h training sessions. Sessions were kept short (1 h, rather than the continuous 24 h training of standard AR-SAT) to limit GCaMP8s photobleaching and because mice could not be housed long term in an open cage. Starting the day after habituation, mice underwent 3 control ACC sessions, in which every trial initiation delivered water with the same timing as SAT, followed by 5 AR-SAT sessions, in which every trial was rewarded and an air-puff precede water on 80% of trials. After each session, mice were returned to their home-cage without water access till the next day’s session.

Tethered, water-deprived animals performed fewer trials than freely-moving mice in standard AR-SAT (tethered, 125 ± 3 trials for *N* = 6 mice; freely-moving AR-SAT, 488 ± 37 trials per day for *N* = 8 mice), likely because of the restricted 1 h training window. No mouse lost > 15% of its initial body weight during the 8-day training period. Behavioral performance (L_Stim_ - L_NoStim_) was calculated as described above, from mean anticipatory lick rates across each 1 h session and, separately, from the last 20% of trials in each session (Figure 6).

After training was completed, animals were perfused as described above. The fiber-implant was removed, and brains were sectioned and imaged on a BZ-X710 microscope (Keyence; Osaka, Japan) with a 10x objective to confirm fiber placement relative to GCaMP8s-labeled serotonin neurons in DRN.

### Fiber photometry

*In vivo* serotonin neuronal calcium dynamics was monitored using a multichannel fiber photometry system (RZ10X; Tucker-Davis Technologies, Alachua, FL). Two continuous wave LEDs – 465 nm (40 mA at 330 Hz) to excite the GCaMP8s sensor in a calcium-dependent manner, and a 405 nm isosbestic control LED (35 mA at 210 Hz) to account for motion artifacts and photo-bleaching – were deployed to capture fluorescence signal throughout the training session. Excitation light was passed through dichroic mirrors, combined, and routed through a patch cord (MAF2L1; Thorlabs Inc. Newton, NJ) to the implanted fiber cannula. Emitted fluorescence from the DRN was collected through the same patch cord, filtered, and focused onto a photodetector (LxPS2; Tucker-Davis Technologies). Signals were digitized and recorded (Synapse v98; Tucker-Davis Technologies) at a sampling rate of 1017 Hz.

Fiber photometry data was extracted and analyzed using custom scripts in Python (v3.11.4, Python software foundation) based on ^80^. Signals were not filtered or downsampled. To correct for photobleaching, a double exponential curve-fitting model was applied separately to the 405 nm isosbestic signal and the 465 nm signal channel for each session of an animal, and the resulting fit was subtracted from each channel. Motion artifacts were then corrected by fitting the detrended 405 nm isosbestic channel to the detrended 465 nm signal channel using a simple linear regression, and subtracting it from the detrended 465 nm signal. Corrected signals for each session were then used to calculate calcium dynamics. Relative fluorescence, ΔF/F = (F_465_ − F_405_)/F_405_. ΔF/F trace for each session was then *z*-scored to baseline 100–300 ms prior to behavioral event per trial to generate a trial-averaged peri-event time histogram (PETH). To calculate stimulus-evoked PETH, *z*-scoring was done to a baseline period of 100–300 ms before the airpuff/fake solenoid onset (Figure 6H and 6I). Similarly, reward-evoked responses were calculated by *z*-scoring to a similar interval before water solenoid onset (Figure 6J and 6K).

## QUANTIFICATION & STATISTICAL ANALYSIS

Statistical tests and graphing were performed with OriginPro (2022; OriginLab Corporation, Northampton, MA) and/or custom-written codes in Matlab (2026a; Mathworks) for permutation-based hypothesis testing for cumulative distribution histograms (CDHs) and linear mixed effects models.

To leverage the large numbers of measurements per animal (thousands of synapses), synapse sizes were compared using CDHs. Because each mouse contributed unequal numbers of synapses (total, POm-assigned and POm-adjacent), a random subset of synaptic puncta were drawn without replacement from each mouse, no larger than the smallest per-animal synapse count among the groups being compared. Exact sample sizes for different groups are included in the figure legends; CDHs in the figures show one instance of this sampling. CDHs were compared with an animal-level permutation test based on the two-sample Kolmogorov-Smirnov *D*-statistic, using this balanced within-animal subsampling. On each iteration, the per-animal subsets were pooled within each group and *D* was calculated for each pair of groups; the mean across 10,000 iterations gave the observed mean *D*. To generate a null distribution, the same subsampling was performed after randomly shuffling group labels across mice (preserving group sizes), and *D*-values were calculated between the shuffled groups, again for 10,000 iterations. *P*-values were calculated as fraction of permuted *D*-statistic distribution ≥ observed mean *D* value, i.e., (1 + number of permuted *D* values ≥ observed mean *D*) / (1 + number of shuffling iterations). 1 was added to both the numerator and denominator to avoid *p* = 0; ^81^. For Figures 2 and S1, *p-*values were adjusted for multiple comparisons using the Holm-Bonferroni procedure.

Repeated measurements were analyzed with linear mixed effects models (LMMs), fitted by restricted maximum likelihood, with Satterthwaite-approximated degrees of freedom. LMMs used all available observations, and missing values were not imputed. All *post hoc* comparisons were made using Holm-Bonferroni corrected tests. Residuals were checked for normality and constant variance. For testing effects of stimulus-only and reward-only trials on mouse behavior, anticipatory licking performance was modeled with contingency (between-subject), training day (within-subject), and their interaction as fixed effects and mouse as a random intercept. *Post hoc* tests compared performance across contingencies within each day. For fiber photometry, the blank/stimulus reward-response ratio was modeled with training phase (ACC *vs AR-SAT*) and session (days of training nested within phase) as fixed effects, and mouse and mouse × phase as random intercepts. Each AR-SAT session was compared with the mean of ACC days 1–3 (Holm-Bonferroni corrected *p*-values).

For bar graphs, all values were averaged within and then across animals within a group; data are mean ± SEM. Differences in anticipatory licking to stimulus *vs* blank trials were compared using paired t-tests. Synapse sizes across training groups within a layer were compared either with unpaired t-tests for two groups or with one-way ANOVA followed by Holm-Bonferroni corrected *post hoc* tests when comparing three or more groups. Sample sizes and *p*-values are given in the main text and figure legends. Power analyses were not performed. Sex was not analyzed as a biological variable, as splitting groups by sex substantially reduced statistical power, and such analyses are beyond the scope of this study.

## REFERENCES

1. Delamater, A.R. (1995). Outcome-selective effects of intertrial reinforcement in a Pavlovian appetitive conditioning paradigm with rats. Animal Learning & Behavior 23, 31–39. 10.3758/BF03198013.

2. Rescorla, R., and Wagner, A. (1972). A theory of Pavlovian conditioning: Variations in the effectiveness of reinforcement and nonreinforcement. In Classical Conditioning II: Current Research and Theory.

3. Dudley, R.T., and Papini, M.R. (1995). Pavlovian performance of rats following unexpected reward omissions. Learning and Motivation 26, 63–82. 10.1016/0023-9690(95)90011-X.

4. Bouton, M.E., and Sunsay, C. (2003). Importance of trials versus accumulating time across trials in partially reinforced appetitive conditioning. J Exp Psychol Anim Behav Process 29, 62–77.

5. Harris, J.A., Kwok, D.W.S., and Gottlieb, D.A. (2019). The partial reinforcement extinction effect depends on learning about nonreinforced trials rather than reinforcement rate. Journal of Experimental Psychology: Animal Learning and Cognition 45, 485–501. 10.1037/xan0000220.

6. Stanhope, K.J. (1990). Effect of intertrial unconditioned stimulus (US) presentations upon responding to a conditioned stimulus predictive of either the same or a different appetitive US. Learning and Motivation 21, 266–286. 10.1016/0023-9690(90)90009-D.

7. Gibbon, J., Farrell, L., Locurto, C.M., Duncan, H.J., and Terrace, H.S. (1980). Partial reinforcement in autoshaping with pigeons. Animal Learning & Behavior 8, 45–59. 10.3758/BF03209729.

8. Shuler, M.G., and Bear, M.F. (2006). Reward timing in the primary visual cortex. Science 311, 1606–1609. 10.1126/science.1123513.

9. He, K., Huertas, M., Hong, S.Z., Tie, X., Hell, J.W., Shouval, H., and Kirkwood, A. (2015). Distinct Eligibility Traces for LTP and LTD in Cortical Synapses. Neuron 88, 528–538. 10.1016/j.neuron.2015.09.037.

10. Kuhlman, S.J., O’Connor, D.H., Fox, K., and Svoboda, K. (2014). Structural Plasticity within the Barrel Cortex during Initial Phases of Whisker-Dependent Learning. J. Neurosci. 34, 6078–6083.

11. Rabinovich, R.J., Kato, D.D., and Bruno, R.M. (2022). Learning enhances encoding of time and temporal surprise in mouse primary sensory cortex. Nat Commun 13, 5504. 10.1038/s41467-022-33141-y.

12. Richards, B.A., and Lillicrap, T.P. (2019). Dendritic solutions to the credit assignment problem. Curr Opin Neurobiol 54, 28–36. 10.1016/j.conb.2018.08.003.

13. Chen, J.L., Margolis, D.J., Stankov, A., Sumanovski, L.T., Schneider, B.L., and Helmchen, F. (2015). Pathway-specific reorganization of projection neurons in somatosensory cortex during learning. Nat. Neurosci. 18, 1101–1108. 10.1038/nn.4046.

14. Li, J., Zhou, R., Wang, J., Zhang, X., Li, Y., Li, C.E., He, B., Li, C., Li, C., Long, S., et al. (2025). Dynamic redistribution of AMPA receptors toward memory-related neuronal ensembles in mice barrel cortex during sensory learning. Neuron 113, 2979–2996.e8. 10.1016/j.neuron.2025.06.002.

15. La Terra, D., Bjerre, A.-S., Rosier, M., Masuda, R., Ryan, T.J., and Palmer, L.M. (2022). The role of higher-order thalamus during learning and correct performance in goal-directed behavior. Elife 11, e77177. 10.7554/eLife.77177.

16. Furutachi, S., Franklin, A.D., Aldea, A.M., Mrsic-Flogel, T.D., and Hofer, S.B. (2024). Cooperative thalamocortical circuit mechanism for sensory prediction errors. Nature, 1–9. 10.1038/s41586-024-07851-w.

17. Mo, C., McKinnon, C., and Murray Sherman, S. (2024). A transthalamic pathway crucial for perception. Nat Commun 15, 6300. 10.1038/s41467-024-50163-w.

18. Pardi, M.B., Vogenstahl, J., Dalmay, T., Spanò, T., Pu, D.-L., Naumann, L.B., Kretschmer, F., Sprekeler, H., and Letzkus, J.J. (2020). A thalamocortical top-down circuit for associative memory. Science 370, 844–848. 10.1126/science.abc2399.

19. Audette, N.J., Bernhard, S.M., Ray, A., Stewart, L.T., and Barth, A.L. (2019). Rapid Plasticity of Higher-Order Thalamocortical Inputs during Sensory Learning. Neuron 103, 277–291.e4. 10.1016/j.neuron.2019.04.037.

20. Ray, A., Christian, J.A., Mosso, M.B., Park, E., Wegner, W., Willig, K.I., and Barth, A.L. (2023). Quantitative Fluorescence Analysis Reveals Dendrite-Specific Thalamocortical Plasticity in L5 Pyramidal Neurons during Learning. J Neurosci 43, 584–600. 10.1523/JNEUROSCI.1372-22.2022.

21. Qi, J., Ye, C., Naskar, S., Inácio, A.R., and Lee, S. (2022). Posteromedial thalamic nucleus activity significantly contributes to perceptual discrimination. PLoS Biol 20, e3001896. 10.1371/journal.pbio.3001896.

22. Williams, L.E., and Holtmaat, A. (2019). Higher-Order Thalamocortical Inputs Gate Synaptic Long-Term Potentiation via Disinhibition. Neuron 101, 91–102.e4. 10.1016/j.neuron.2018.10.049.

23. Heimburg, F., Mari Saluti, N., Oettl, L.-L., Timm, J., Ziegler, K., Bortolozzo-Gleich, M.H., Kuner, T., and Groh, A. (2026). Thalamocortical bursts encode reward contingencies and drive associative learning. Nat Commun 17, 8170. 10.1038/s41467-026-76581-6.

24. Christian, J.A., Park, E., and Barth, A.L. (2026). Association learning drives synaptic plasticity at feedforward synapses in somatosensory cortex. Cereb Cortex 36, bhag047. 10.1093/cercor/bhag047.

25. Dobrzanski, G., Lukomska, A., Zakrzewska, R., Posluszny, A., Kanigowski, D., Urban-Ciecko, J., Liguz-Lecznar, M., and Kossut, M. (2022). Learning-induced plasticity in the barrel cortex is disrupted by inhibition of layer 4 somatostatin-containing interneurons. Biochim Biophys Acta Mol Cell Res 1869, 119146. 10.1016/j.bbamcr.2021.119146.

26. Mosso, M.B., Zhu, M., Ma, X., Park, E., and Barth, A.L. (2025). Long-lasting, subtype-specific regulation of somatostatin interneurons during sensory learning. Sci Adv 11, eadt8956. 10.1126/sciadv.adt8956.

27. Zhu, M., Kuhlman, S.J., and Barth, A.L. (2024). Transient enhancement of stimulus-evoked activity in neocortex during sensory learning. Learn Mem 31, a053870. 10.1101/lm.053870.123.

28. Le Merre, P., Esmaeili, V., Charrière, E., Galan, K., Salin, P.-A., Petersen, C.C.H., and Crochet, S. (2018). Reward-Based Learning Drives Rapid Sensory Signals in Medial Prefrontal Cortex and Dorsal Hippocampus Necessary for Goal-Directed Behavior. Neuron 97, 83–91.e5. 10.1016/j.neuron.2017.11.031.

29. Gross, G.G., Junge, J.A., Mora, R.J., Kwon, H.-B., Olson, C.A., Takahashi, T.T., Liman, E.R., Ellis-Davies, G.C.R., McGee, A.W., Sabatini, B.L., et al. (2013). Recombinant probes for visualizing endogenous synaptic proteins in living neurons. Neuron 78, 971–985. 10.1016/j.neuron.2013.04.017.

30. Grossman, C.D., Bari, B.A., and Cohen, J.Y. (2022). Serotonin neurons modulate learning rate through uncertainty. Current Biology 32, 586–599.e7. 10.1016/j.cub.2021.12.006.

31. Miyazaki, K., Miyazaki, K.W., Yamanaka, A., Tokuda, T., Tanaka, K.F., and Doya, K. (2018). Reward probability and timing uncertainty alter the effect of dorsal raphe serotonin neurons on patience. Nat Commun 9, 2048. 10.1038/s41467-018-04496-y.

32. Cohen, J.Y., Amoroso, M.W., and Uchida, N. (2015). Serotonergic neurons signal reward and punishment on multiple timescales. eLife 4, e06346. 10.7554/eLife.06346.

33. Bernhard, S.M., Lee, J., Zhu, M., Hsu, A., Erskine, A., Hires, S.A., and Barth, A.L. (2020). An automated homecage system for multiwhisker detection and discrimination learning in mice. PLoS One 15, e0232916. 10.1371/journal.pone.0232916.

34. Kim, J., Zhao, T., Petralia, R.S., Yu, Y., Peng, H., Myers, E., and Magee, J.C. (2011). mGRASP enables mapping mammalian synaptic connectivity with light microscopy. Nat Methods 9, 96–102. 10.1038/nmeth.1784.

35. Ray, A., Loghinov, I., Ravindranath, V., and Barth, A.L. (2024). Early hippocampal hyperexcitability and synaptic reorganization in mouse models of amyloidosis. iScience 27, 110629. 10.1016/j.isci.2024.110629.

36. Guo, S.-M., Veneziano, R., Gordonov, S., Li, L., Danielson, E., Perez de Arce, K., Park, D., Kulesa, A.B., Wamhoff, E.-C., Blainey, P.C., et al. (2019). Multiplexed and high-throughput neuronal fluorescence imaging with diffusible probes. Nat Commun 10, 4377. 10.1038/s41467-019-12372-6.

37. Williams, D.A., Todd, T.P., Chubala, C.M., and Ludvig, E.A. (2017). Intertrial unconditioned stimuli differentially impact trace conditioning. Learn Behav 45, 49–61. 10.3758/s13420-016-0240-3.

38. Berger, B., Gaspar, P., and Verney, C. (1991). Dopaminergic innervation of the cerebral cortex: unexpected differences between rodents and primates. Trends Neurosci 14, 21–27. 10.1016/0166-2236(91)90179-x.

39. Matias, S., Lottem, E., Dugué, G.P., and Mainen, Z.F. (2017). Activity patterns of serotonin neurons underlying cognitive flexibility. Elife 6, e20552. 10.7554/eLife.20552.

40. Li, Y., Zhong, W., Wang, D., Feng, Q., Liu, Z., Zhou, J., Jia, C., Hu, F., Zeng, J., Guo, Q., et al. (2016). Serotonin neurons in the dorsal raphe nucleus encode reward signals. Nat Commun 7, 10503. 10.1038/ncomms10503.

41. Zhong, W., Li, Y., Feng, Q., and Luo, M. (2017). Learning and Stress Shape the Reward Response Patterns of Serotonin Neurons. J Neurosci 37, 8863–8875. 10.1523/JNEUROSCI.1181-17.2017.

42. Ren, J., Friedmann, D., Xiong, J., Liu, C.D., Ferguson, B.R., Weerakkody, T., DeLoach, K.E., Ran, C., Pun, A., Sun, Y., et al. (2018). Anatomically Defined and Functionally Distinct Dorsal Raphe Serotonin Sub-systems. Cell 175, 472–487.e20. 10.1016/j.cell.2018.07.043.

43. Iigaya, K., Fonseca, M.S., Murakami, M., Mainen, Z.F., and Dayan, P. (2018). An effect of serotonergic stimulation on learning rates for rewards apparent after long intertrial intervals. Nat Commun 9, 2477. 10.1038/s41467-018-04840-2.

44. Kanen, J.W., Apergis-Schoute, A.M., Yellowlees, R., Arntz, F.E., van der Flier, F.E., Price, A., Cardinal, R.N., Christmas, D.M., Clark, L., Sahakian, B.J., et al. (2021). Serotonin depletion impairs both Pavlovian and instrumental reversal learning in healthy humans. Mol Psychiatry 26, 7200–7210. 10.1038/s41380-021-01240-9.

45. Clarke, H.F., Walker, S.C., Crofts, H.S., Dalley, J.W., Robbins, T.W., and Roberts, A.C. (2005). Prefrontal serotonin depletion affects reversal learning but not attentional set shifting. The Journal of Neuroscience 25, 532–538. 10.1523/JNEUROSCI.3690-04.2005.

46. Paquelet, G.E., Carrion, K., Lacefield, C.O., Zhou, P., Hen, R., and Miller, B.R. (2022). Single-cell activity and network properties of dorsal raphe nucleus serotonin neurons during emotionally salient behaviors. Neuron 110, 2664–2679.e8. 10.1016/j.neuron.2022.05.015.

47. Hong, S.Z., Mesik, L., Grossman, C.D., Cohen, J.Y., Lee, B., Severin, D., Lee, H.-K., Hell, J.W., and Kirkwood, A. (2022). Norepinephrine potentiates and serotonin depresses visual cortical responses by transforming eligibility traces. Nat Commun 13, 3202. 10.1038/s41467-022-30827-1.

48. Jang, H.-J., Cho, K.-H., Park, S.-W., Kim, M.-J., Yoon, S.H., and Rhie, D.-J. (2012). Layer-specific serotonergic facilitation of IPSC in layer 2/3 pyramidal neurons of the visual cortex. J Neurophysiol 107, 407–416. 10.1152/jn.00535.2011.

49. Watkins de Jong, L., Nejad, M.M., Yoon, E., Cheng, S., and Diba, K. (2023). Optogenetics reveals paradoxical network stabilizations in hippocampal CA1 and CA3. Curr Biol 33, 1689–1703.e5. 10.1016/j.cub.2023.03.032.

50. Li, N., Chen, S., Guo, Z.V., Chen, H., Huo, Y., Inagaki, H.K., Chen, G., Davis, C., Hansel, D., Guo, C., et al. Spatiotemporal constraints on optogenetic inactivation in cortical circuits. eLife 8, e48622. 10.7554/eLife.48622.

51. Baumgarten, H.G., and Lachenmayer, L. (2004). Serotonin neurotoxins--past and present. Neurotox Res 6, 589–614. 10.1007/BF03033455.

52. Baumgarten, H.G., and Lachenmayer, L. (1972). 5,7-Dihydroxytryptamine: Improvement in chemical lesioning of indoleamine neurons in the mammalian brain. Z.Zellforsch 135, 399–414. 10.1007/BF00307184.

53. Song, J.H., Friedmann, D., Wu, Y., Moses, A., Baruni, J.K., Yuan, Y., Rana, I., Zhao, K., Hindmarsh Sten, T., Wang, Q., et al. (2026). Architecture of the serotonergic projectome in the mouse brain. Cell. 10.1016/j.cell.2026.08.022.

54. Brandalise, F., Chéreau, R., Chen, I.-W., van Oorschot, D., Morin Raig, C., Bawa, T., Mule, N., Pagès, S., Markopoulos, F., and Holtmaat, A. (2025). Thalamocortical feedback selectively controls pyramidal neuron excitability. Nat Commun 16, 5663. 10.1038/s41467-025-60835-w.

55. Park, E., Kuljis, D.A., Swindell, R.A., Ray, A., Zhu, M., Christian, J.A., and Barth, A.L. (2025). Somatostatin neurons detect stimulus-reward contingencies to reduce neocortical inhibition during learning. Cell Rep 44, 115606. 10.1016/j.celrep.2025.115606.

56. Park, E., Kuljis, D.A., Myal, S.E., Christian, J.A., and Barth, A.L. (2026). Sexually dimorphic plasticity of PV inhibition in sensory neocortex during learning. Sci Rep 16, 4364. 10.1038/s41598-025-34400-w.

57. Harkin, E.F., Grossman, C.D., Cohen, J.Y., Béïque, J.-C., and Naud, R. (2025). A prospective code for value in the serotonin system. Nature 641, 952–959. 10.1038/s41586-025-08731-7.

58. Bari, A., Theobald, D.E., Caprioli, D., Mar, A.C., Aidoo-Micah, A., Dalley, J.W., and Robbins, T.W. (2010). Serotonin modulates sensitivity to reward and negative feedback in a probabilistic reversal learning task in rats. Neuropsychopharmacology 35, 1290–1301. 10.1038/npp.2009.233.

59. Hyun, J.H., Hannan, P., Iwamoto, H., Blakely, R.D., and Kwon, H.-B. (2023). Serotonin in the orbitofrontal cortex enhances cognitive flexibility. Preprint at bioRxiv, 10.1101/2023.03.09.531880 10.1101/2023.03.09.531880.

60. Barth, A.L., Christian, J.A., and Ray, A. (2025). Learning, prediction accuracy, and neural plasticity in sensory cortex. Curr Opin Neurobiol 93, 103088. 10.1016/j.conb.2025.103088.

61. Férézou, I., Cauli, B., Hill, E.L., Rossier, J., Hamel, E., and Lambolez, B. (2002). 5-HT3 Receptors Mediate Serotonergic Fast Synaptic Excitation of Neocortical Vasoactive Intestinal Peptide/Cholecystokinin Interneurons. J Neurosci 22, 7389–7397. 10.1523/JNEUROSCI.22-17-07389.2002.

62. Miyano, R., Onishi, T., Tabuchi, E., Hirose, K., and Sakaba, T. (2026). Serotonin potentiates presynaptic calcium currents and transmitter release at cortical synapses. Proceedings of the National Academy of Sciences 123, e2523559123. 10.1073/pnas.2523559123.

63. Baker, A.L., and Gulledge, A.T. (2025). Afferent-specific modulation of excitatory synaptic transmission by acetylcholine and serotonin in the prelimbic cortex. Preprint at bioRxiv: The Preprint Server for Biology, 10.1101/2025.05.04.652144 10.1101/2025.05.04.652144.

64. Crunelli, V., Morais, T.P., Connelly, W.M., Salamanca, G., Vaz, S.H., Sebastião, A.M., Bombardi, C., and Di Giovanni, G. (2026). Thalamic 5-HT2A receptor activation reduces GABA uptake, increases tonic GABAA inhibition and induces absence seizures in Wistar rats. Neuropharmacology 298, 111073. 10.1016/j.neuropharm.2026.111073.

65. Verkhratsky, A., Parpura, V., Scuderi, C., and Li, B. (2021). Astroglial Serotonin Receptors as the Central Target of Classic Antidepressants. In Astrocytes in Psychiatric Disorders, B. Li, V. Parpura, A. Verkhratsky, and C. Scuderi, eds. (Springer International Publishing), pp. 317–347. 10.1007/978-3-030-77375-5_13.

66. Monckton, J.E., and McCormick, D.A. (2002). Neuromodulatory Role of Serotonin in the Ferret Thalamus. Journal of Neurophysiology 87, 2124–2136. 10.1152/jn.00650.2001.

67. Reggiani, J.D.S., Jiang, Q., Barbini, M., Lutas, A., Liang, L., Fernando, J., Deng, F., Wan, J., Li, Y., Chen, C., et al. (2023). Brainstem serotonin neurons selectively gate retinal information flow to thalamus. Neuron 111, 711–726.e11. 10.1016/j.neuron.2022.12.006.

68. McKinnon, C., Mo, C., and Sherman, S.M. (2025). Disruption of Transthalamic Circuitry from the Primary Visual Cortex Impairs Visual Discrimination in Mice. J Neurosci 45, e0002252025. 10.1523/JNEUROSCI.0002-25.2025.

69. Neske, G.T., and Cardin, J.A. (2025). Higher-order thalamic input to cortex selectively conveys state information. Cell Rep 44, 115292. 10.1016/j.celrep.2025.115292.

70. Jurjut, O., Georgieva, P., Busse, L., and Katzner, S. (2017). Learning Enhances Sensory Processing in Mouse V1 before Improving Behavior. J Neurosci 37, 6460–6474. 10.1523/JNEUROSCI.3485-16.2017.

71. Lacefield, C.O., Pnevmatikakis, E.A., Paninski, L., and Bruno, R.M. (2019). Reinforcement Learning Recruits Somata and Apical Dendrites across Layers of Primary Sensory Cortex. Cell Rep 26, 2000–2008.e2. 10.1016/j.celrep.2019.01.093.

72. Fiorillo, C.D., Tobler, P.N., and Schultz, W. (2003). Discrete coding of reward probability and uncertainty by dopamine neurons. Science 299, 1898–1902. 10.1126/science.1077349.

73. Su, Z., Kosillo, P., Jung, K., Chen, S., Summers, M.T., Piet, A., Hou, H., Hagihara, K.M., Friedmann, D., Ho-Shing, O., et al. (2026). Topographic structure and function of locus coeruleus noradrenaline neurons. Nature. 10.1038/s41586-026-11026-0.

74. Gerfen, C.R., Paletzki, R., and Heintz, N. (2013). GENSAT BAC Cre-Recombinase Driver Lines to Study the Functional Organization of Cerebral Cortical and Basal Ganglia Circuits. Neuron 80, 1368–1383. 10.1016/j.neuron.2013.10.016.

75. Wegner, W., Steffens, H., Gregor, C., Wolf, F., and Willig, K.I. (2022). Environmental enrichment enhances patterning and remodeling of synaptic nanoarchitecture as revealed by STED nanoscopy. Elife 11, e73603. 10.7554/eLife.73603.

76. Schuman, B., Dellal, S., Prönneke, A., Machold, R., and Rudy, B. (2021). Neocortical Layer 1: An Elegant Solution to Top-Down and Bottom-Up Integration. Annual Review of Neuroscience 44, 221–252. 10.1146/annurev-neuro-100520-012117.

77. Sheng, M., and Hoogenraad, C.C. (2007). The postsynaptic architecture of excitatory synapses: a more quantitative view. Annu Rev Biochem 76, 823–847. 10.1146/annurev.biochem.76.060805.160029.

78. Rodriguez-Moreno, J., Porrero, C., Rollenhagen, A., Rubio-Teves, M., Casas-Torremocha, D., Alonso-Nanclares, L., Yakoubi, R., Santuy, A., Merchan-Pérez, A., DeFelipe, J., et al. (2020). Area-Specific Synapse Structure in Branched Posterior Nucleus Axons Reveals a New Level of Complexity in Thalamocortical Networks. J Neurosci 40, 2663–2679. 10.1523/JNEUROSCI.2886-19.2020.

79. Klimas, A., Gallagher, B.R., Wijesekara, P., Fekir, S., DiBernardo, E.F., Cheng, Z., Stolz, D.B., Cambi, F., Watkins, S.C., Brody, S.L., et al. (2023). Magnify is a universal molecular anchoring strategy for expansion microscopy. Nat Biotechnol 41, 858–869. 10.1038/s41587-022-01546-1.

80. Simpson, E.H., Akam, T., Patriarchi, T., Blanco-Pozo, M., Burgeno, L.M., Mohebi, A., Cragg, S.J., and Walton, M.E. (2024). Lights, fiber, action! A primer on in vivo fiber photometry. Neuron 112, 718–739. 10.1016/j.neuron.2023.11.016.

81. Phipson, B., and Smyth, G.K. (2010). Permutation P-values should never be zero: calculating exact P-values when permutations are randomly drawn. Stat Appl Genet Mol Biol 9, Article39. 10.2202/1544-6115.1585.

