## Supplementary material for "Uncued rewards prevent cortical plasticity during learning through local serotonin signaling": Figure S

Ajit Ray, Qi Li, Joseph A Christian, Kyle O’Berry, Jonah W Henderson, Rong Xu, Yongxin Zhao, Aryn H Gittis, Alison L Barth

Includes Figures S1-S9 & References.

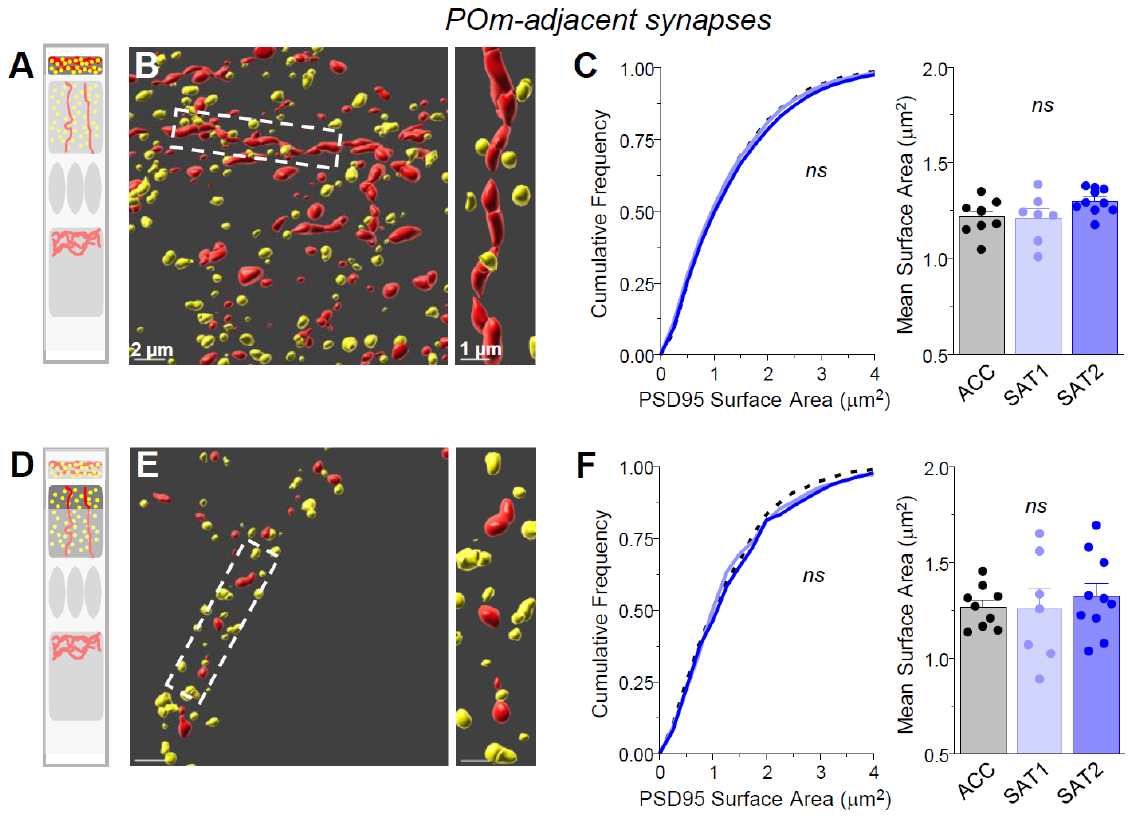

**Figure S1. SAT does not drive plasticity onto L2/3 Pyr neuron synapses near thalamic boutons**.

POm-adjacent synapses were defined as PSD95 puncta from Figure 2 lying 0.5–1 μm from a reconstructed POm bouton (close to, but not touching, boutons).

(A–C) POm-adjacent PSD95 puncta analysis in L1. (A) Schematic of analysis location in S1BF. (B) *Left,* same ROI as Figure 2K middle panel but showing POm-adjacent puncta; *right*, zoom of one POm axon segment (dashed box). (C) Puncta size for ACC, SAT1, and SAT2: cumulative distribution histograms (*left*) and per-animal means (*right*). *N* = 9 (ACC), 7 (SAT1) and 10 (SAT2) mice; *n* = 9,000, 7,000 and 10,000 synapses respectively (1000 synapses subsampled per mouse).

(D–F) As in (A–C), but for POm-adjacent PSD95 puncta analysis in L2 (ROI as in Figure 2N).

*N* = 9 (ACC), 7 (SAT1) and 10 (SAT2) mice; *n* = 450, 350 and 500 synapses (50 synapses per mouse).

Data are mean ± SEM. No differences were significant (permutation tests followed by Holm-Bonferroni corrections for distributions, one-way ANOVA with Holm-Bonferroni corrected *post hoc* tests for bar graphs, *ns*).

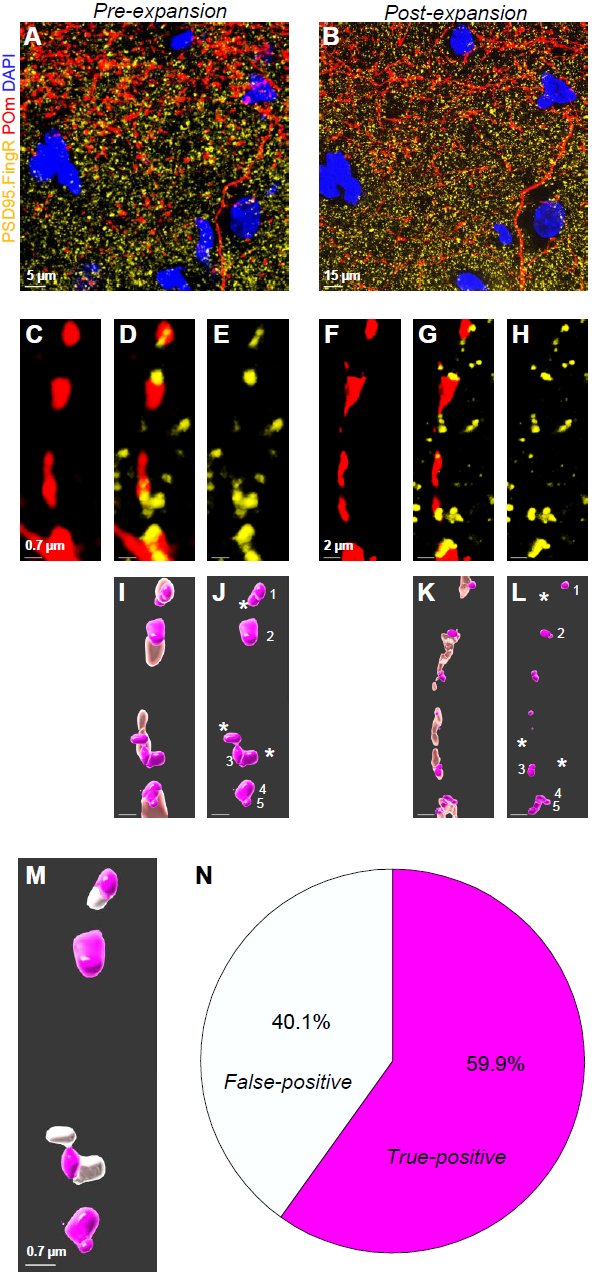

**Figure S2. Estimation of false-positive rate for POm-identity assignment onto L2/3 Pyr synapses.**

POm assignment in confocal images was validated against the same tissue after expansion microscopy with a modified Magnify protocol ^1^.

(A) ROI from a pre-expansion 60x image of superficial S1BF (L1–2) from a Drd3-Cre mouse expressing AAV-DIO-PSD95.FingR-Citrine in L2/3 Pyr neurons (yellow) and AAV-tdTomato in POm boutons (red).

(B) Same ROI from a post-expansion 60x image after performing a modified Magnify protocol, immunostained for Citrine (anti-GFP; yellow) and tdTomato (anti-RFP; red). Expansion factor, ~2.8×, in 1X PBS.

(C–E) Zoom of one L1 POm axon segment contacting PSD95-FingR puncta from (A). POm axon (C), with nearby and bouton-aligned PSD95-FingR puncta (D), and puncta alone (E).

(F–H) As in (C–E), for the same segment post-expansion.

(I and J) Imaris reconstruction of POm boutons (translucent red) and POm-assigned PSD95 puncta (solid pink) from (C–E) in (I), and POm-assigned puncta alone (J). Puncta ≤ 0.15 μm from a bouton (“touching” within diffraction limits) were classified as POm-assigned. Numbers, puncta still assigned after expansion (true-positives); asterisks, puncta no longer close after expansion (false-positives).

(K and L) As in (I and J), for the post-expansion segment from (F–H). The same ≤ 0.15 μm criterion for a post-expansion image corresponds to ≤ ~0.053 μm pre-expansion (assuming expansion factor = ~2.8×). Numbers and asterisks match (J).

(M) Enlarged view of (J) showing true-positive (solid pink) and false-positives (solid white). False-negatives were not quantified.

(N) False-positive rate from 8 independent axonal stretches (~20–50 μm in length) from two different ROIs containing 162 POm-assigned synaptic contacts identified in pre-expansion image (40% false-positive rate pooled across all examined contacts; 36.8 ± 3.6% false-positive rate per axon, *n =* 8 axons).

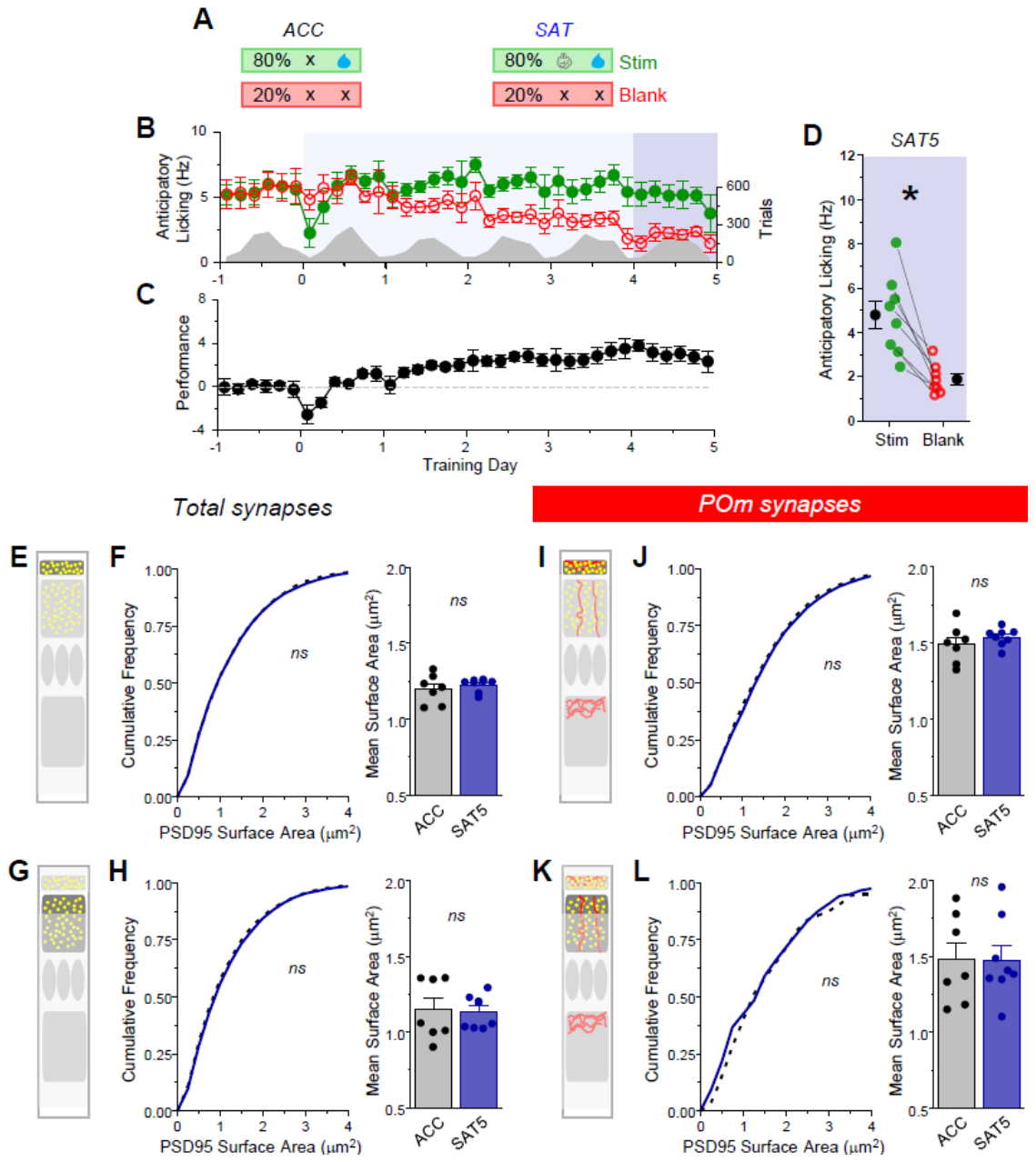

**Figure S3. POm synaptic plasticity onto L2/3 Pyr neurons is not sustained in expert mice.**

(A) Stimulus and reward contingencies during extended ACC and SAT.

(B–D) Mouse behavior, as in Figures 1D, 1E, and 1H. (B) Anticipatory lick frequency for stimulus trials (green circles) or non-stimulus (blank; open red circles) trials; dark blue shading, SAT day 5 (SAT5). Gray, average daily trial number. (C) Performance (L_Stimulus_ − L_Blank_), from (B). Gray dashed line, zero performance. (D) Individual-animal anticipatory licking to stimulus (green) *vs* blank (red) trials over the last 20% of trials for the SAT5; paired t-test, **p* = 0.014. *N* = 8 mice.

(E and F) Total PSD95 puncta analysis in L1. (E) Schematic of analysis location in S1BF. (F) Puncta size for ACC *vs* SAT5: cumulative distribution histograms (*left*) and per-animal means (*right*). *N* = 7 (ACC) and 8 (SAT5) mice; *n* = 7,000 and 8,000 synapses respectively (1,000 synapses subsampled per mouse).

(G and H) As in (E and F), but for total PSD95 puncta analysis in L2. *N* = 7 (ACC) and 8 (SAT5) mice; *n* = 7,000 and 8,000 synapses respectively (1,000 synapses subsampled per mouse).

(I and J) POm-aligned PSD95 puncta analysis in L1, as in (E and F). *N* = 7 (ACC) and 8 (SAT5) mice; *n* = 4,900 and 5,600 synapses respectively (700 synapses subsampled per mouse).

(K and L) POm-aligned PSD95 puncta analysis in L2, as in (G and H). *N* = 7 (ACC) and 8 (SAT5) mice; *n* = 105 and 120 synapses respectively (15 synapses subsampled per mouse).

Data are mean ± SEM; (D) also shows individual animals. No differences were significant (permutation tests for distributions, unpaired t-tests for bar graphs; *ns*).

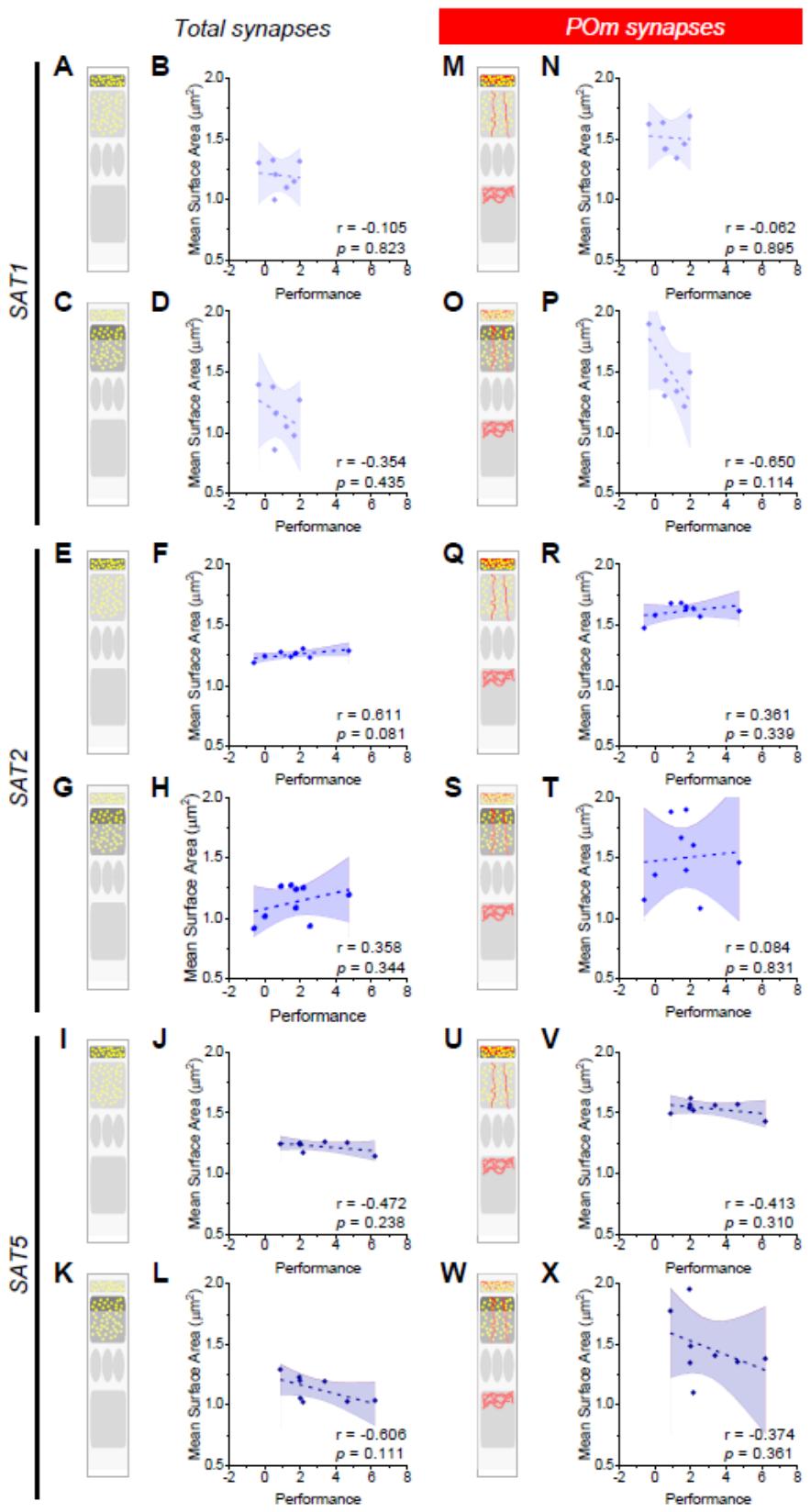

**Figure S4. Synaptic size changes during SAT do not correlate with behavioral performance.**

(A–D) Per-animal total PSD95 puncta size *vs* performance (L_Stimulus_ − L_Blank_, last 20% of trials) on SAT1. (A) Schematic of analysis location in S1BF. (B) Correlation of total PSD95 puncta size *vs* performance for individual animals. (C and D) As in (A and B) but for L2 total PSD95 puncta. *N* = 7 mice.

(E–H) As in (A–D), for SAT2. *N* = 9.

(I–L) As in (A–D), for SAT5. *N* = 8.

(M–X) As in (A–L), but for POm-aligned PSD95 puncta.

Pearson's r and *p* values are shown on the bottom right corner of each graph. Dashed line and shaded areas indicate linear regression line and 95% confidence intervals, respectively.

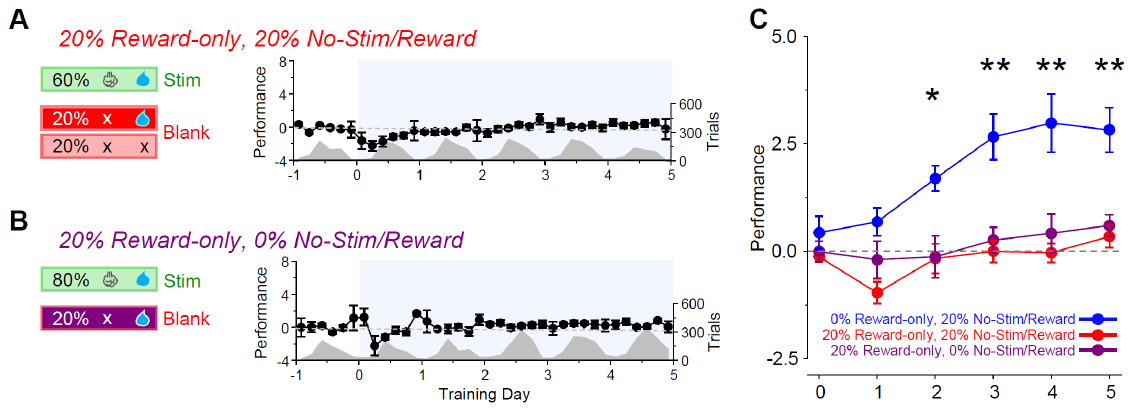

**Figure S5. Blank trials without rewards do not impact reward-only trial-mediated suppression of association learning.**

(A) *Left*, schematic for addition of 20% reward-only trials, maintaining 20% no-stimulus+no-reward trials as in standard SAT, along with 60% stimulus+reward trials. *Right*, performance (L_Stimulus_ − L_No-Stimulus_) during ACC and training (blue shading). Gray dashed line, zero performance; gray average daily trial number. *N* = 9 mice.

(B) As in (A), with 20% reward-only, 80% stimulus+reward and no no-stimulus+no-reward trials (data from Figure 4G). *N* = 8.

(C) Averaged end-of-day performance (last 20% trials) for each paradigm. Blue, standard SAT (80% stimulus+reward, 20% no-stimulus+no-reward, 5 days of training; from Figure 4, *N* = 10) plotted for reference. **p* < 0.05, ***p* < 0.01, standard SAT vs (A) and (B) on SAT days 2–5 (linear mixed effects model with Holm-Bonferroni corrected *post hoc* tests comparing within-day across-groups).

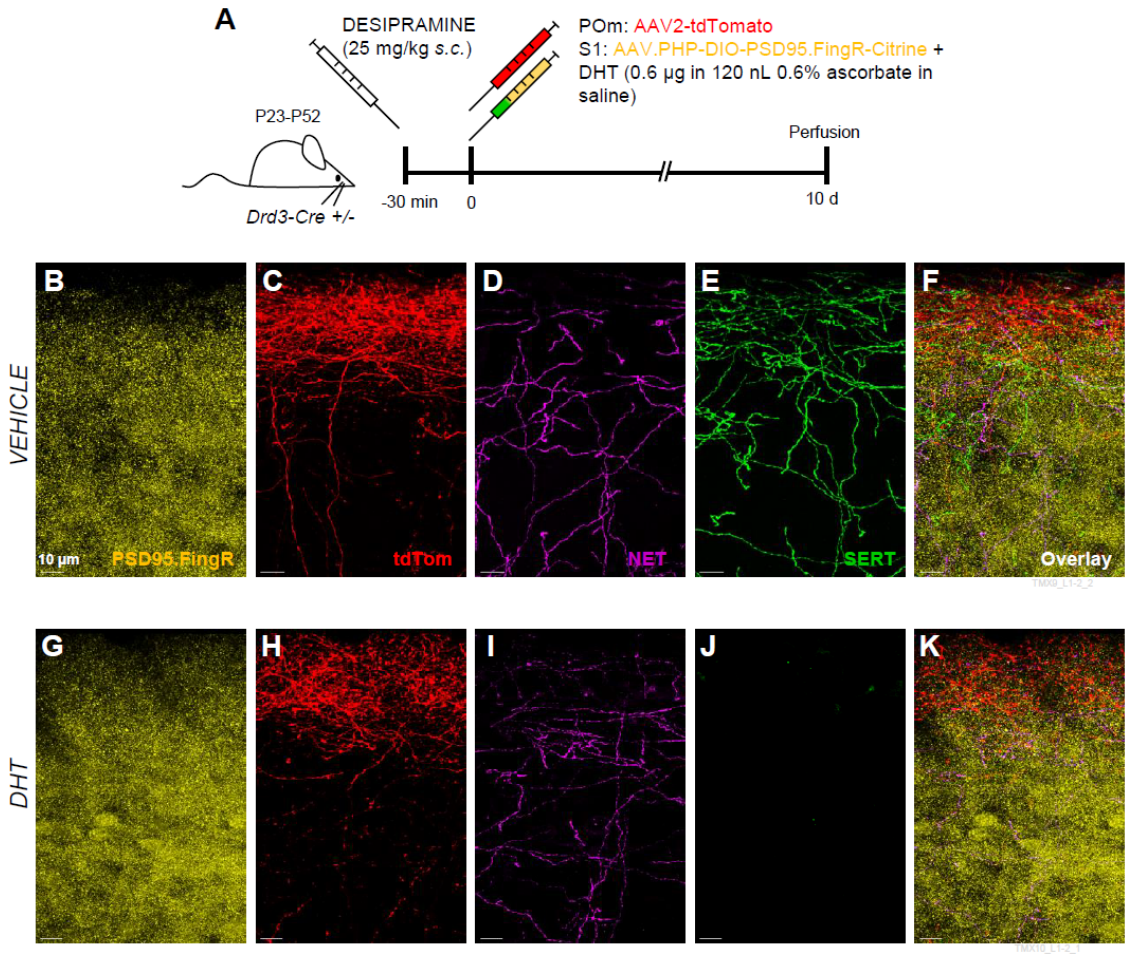

**Figure S6. Selective depletion of serotonin but not norepinephrine by 5,7-DHT in S1BF.**

(A) Injection scheme: desipramine (to protect noradrenergic fibers) *s.c.*, AAV-tdTomato in POm (axon labeling), and AAV-PSD95.FingR (L2/3 Pyr synapse labeling) and 5,7-DHT (local serotonergic fiber lesion) in S1BF.

(B–F) L1–2 ROI from vehicle-injected S1BF showing PSD95.FingR puncta (B; Citrine, yellow), POm axons (C; tdTomato, red; note dense fibers at the top of L1), noradrenergic fibers (D; anti-NET, pink), serotonergic fibers (E; anti-SERT, green), and overlay (F).

(G–K) As in (B–F), for serotonin-depleted (5,7-DHT-injected) tissue; note the near-complete loss of SERT-labeled serotonergic fibers in (J) alongside preserved anti-NET labeled in (I).

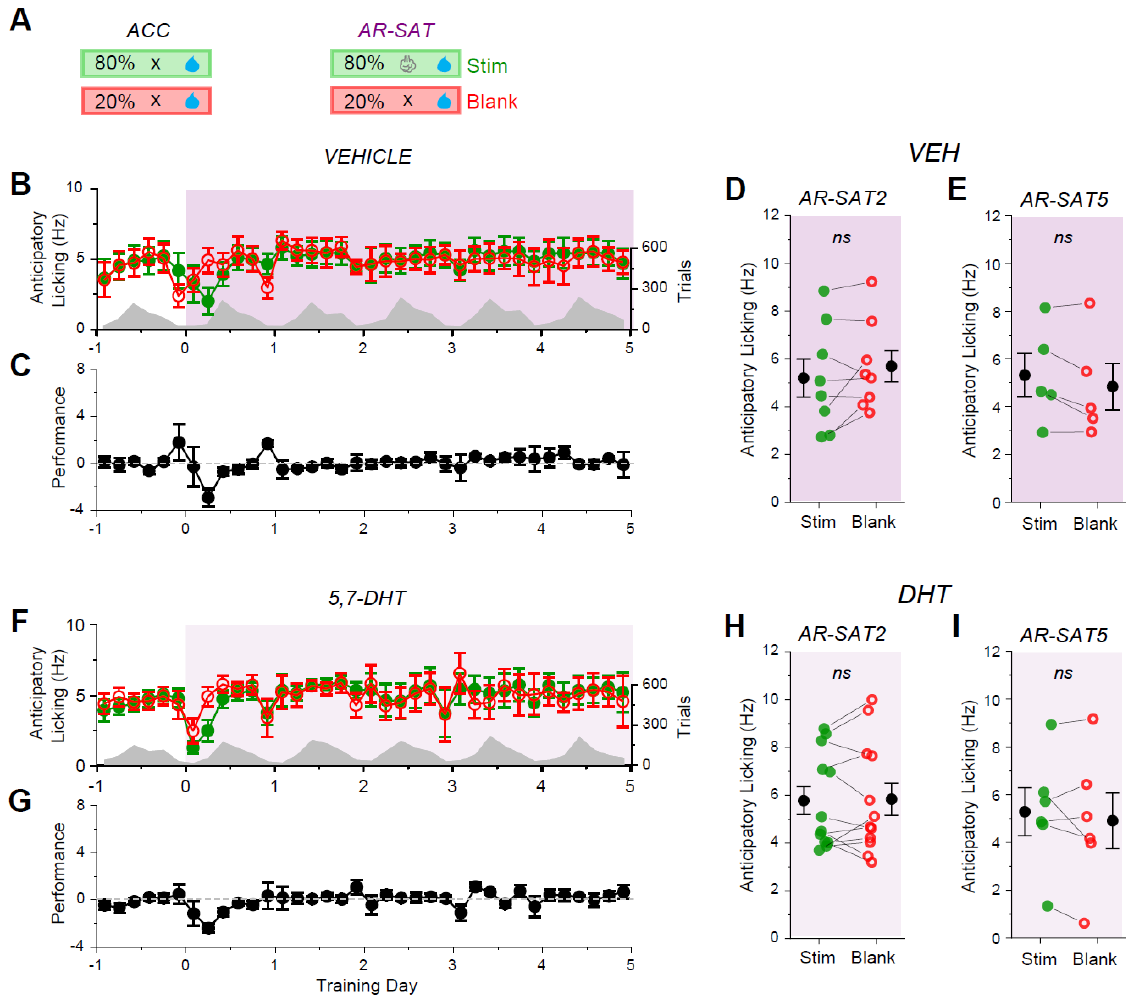

**Figure S7. Learning in AR-SAT does not recover with local serotonin depletion.**

(A) Contingencies during ACC (no stimulus; 80% of trials compared with the remaining 20%) and AR-SAT (80% stimulus+reward, 20% reward-only [blank]).

(B–E) Vehicle (VEH)-injected mice. (B) Anticipatory lick frequency on stimulus+reward (green circles) and reward-only blank (blank, open red circles) trials; mauve shading, AR-SAT; gray, average daily trial number. (C) Performance (L_Stimulus_ − L_Blank_) from (B); gray dashed line, zero performance. (D and E) Individual-animal licking over the last 20% of trials on AR-SAT2+VEH (D; *N* = 8 mice; includes animals for both VEH training groups) and AR-SAT5+VEH (E; *N* = 5 mice).

(F–I) As in (B–E), for mice with local serotonin depletion in S1BF using 5,7-DHT (DHT). *N* = 12 (AR-SAT2+DHT; includes animals for both DHT training groups) and *N* = 6 (AR-SAT5+DHT) mice.

Dot plots show mean ± SEM and individual animals. No differences were significant (paired t-tests; *ns*).

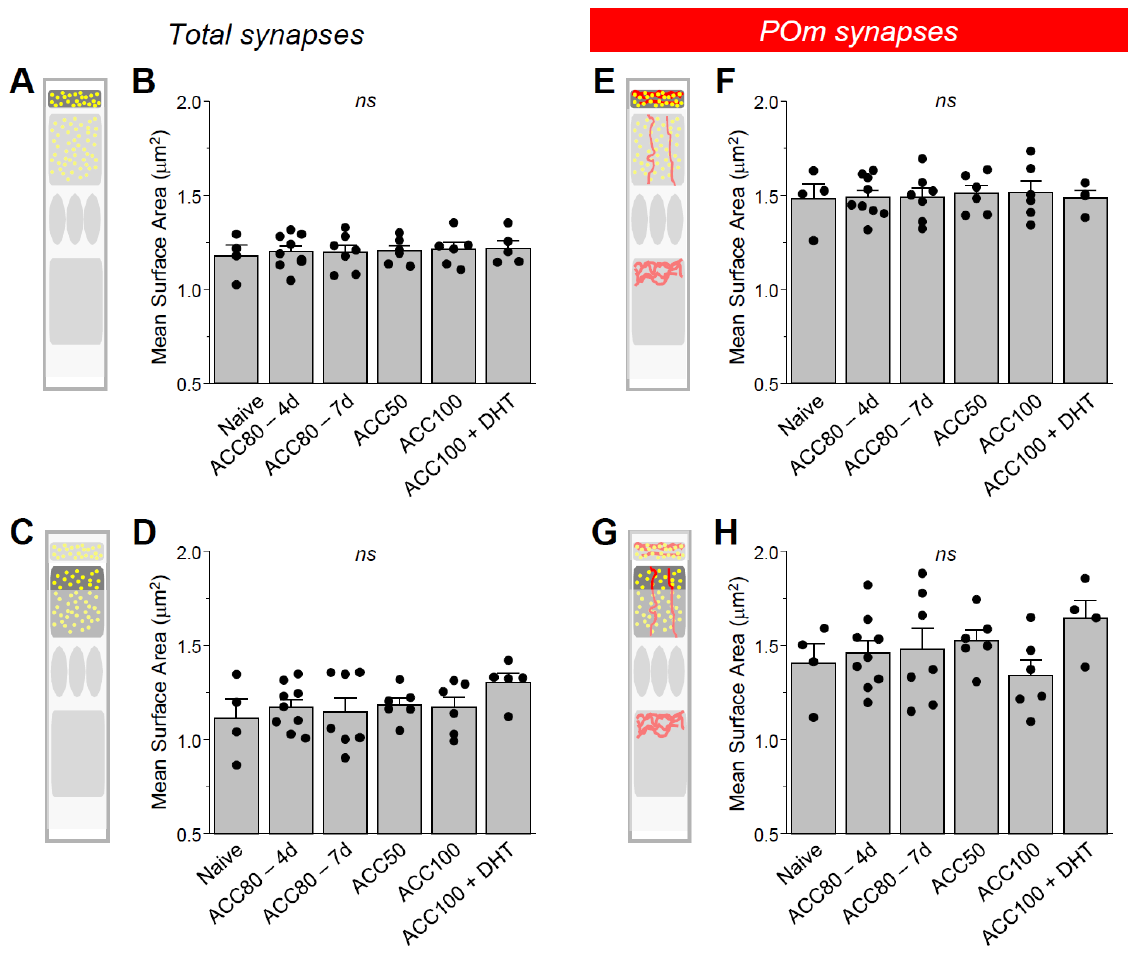

**Figure S8. Thalamocortical synapses onto L2/3 Pyr neurons are not sensitive to reward probabilities.**

(A and B) Total PSD95 puncta size in L1, averaged by animal, across control groups. (A) Schematic of analysis location in S1BF. (B) Naive (home cage; N = 4 mice); ACC80-4d (control for SAT1 and SAT2, Figure 2; *N* = 9); ACC80-7d (control for SAT5, Figure S3; *N* = 7); ACC50 (control for PSE2, Figure 3; *N* = 6); ACC100 (control for AR-SAT2, Figure 5; *N* = 6); ACC100 + DHT (control for AR-SAT2 with serotonin depletion, Figure 7; *N* = 5).

(C and D) As in (A and B), but for total PSD95 puncta in L2.

(E–H) As in (A–D), but for POm-aligned puncta in L1 (E and F) and L2 (G and H). *N* as in (B), except for ACC100 + DHT (*N* = 4; POm labeling absent in one mouse).

Data are mean ± SEM. No differences were significant by one-way ANOVA (*ns*). An unpaired t-test of ACC100 *vs* ACC100+DHT for L2 POm synapses gave *p* < 0.05 (unadjusted for multiple comparisons).

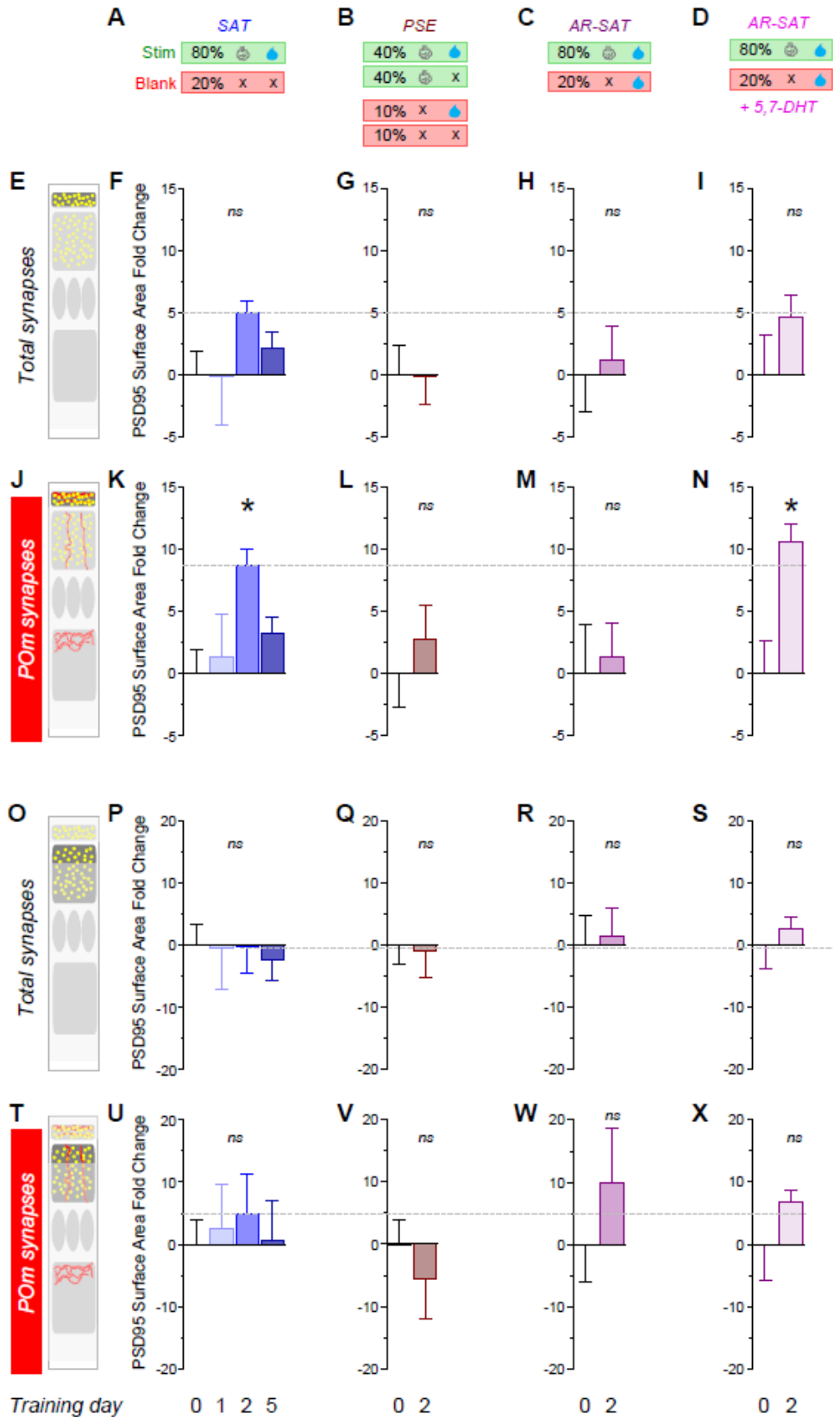

**Figure S9. Fold-change in size of L1 and L2 synapses onto L2/3 Pyr neurons across training paradigms.**

Fold changes are expressed as each animal’s mean puncta surface area normalized to the mean of its ACC control group. The data are from Figures 2, 3, 5, 7, and Figure S3.

(A–D) Stimulus and reward contingencies during SAT (A), PSE (B), AR-SAT (C), and serotonin-depleted AR-SAT (D).

(E–I) Total PSD95 puncta analysis in L1. (E) Schematic of analysis location in S1BF. (F) SAT1, SAT2, and SAT5 *vs* ACC (0 or baseline; 80% reward, 20% blank). (G) PSE2 *vs* ACC (0; 50% reward, 50% blank). (H) AR-SAT2 *vs* ACC (0; 100% reward). (I) Serotonin-depleted AR-SAT2 *vs* serotonin-depleted ACC (0; 100% reward). ACC animals spent 4 days in training cage, except for (F; pool of ACC animals analyzed for SAT1, SAT2, and SAT7; 3–7 days in cage). Gray dashed line, mean fold change in puncta size in SAT2 mice.

(J–N) As in (E–I), but for POm-assigned puncta analysis in L1. **p* = 0.003 for (K) comparing ACC *vs* SAT2, Holm-Bonferroni corrected *post hoc* test after one-way ANOVA. **p* = 0.005 for (N), unpaired t-test.

(O–S) As in (E–I), but for total PSD95 puncta analysis in L2.

(U–X) As in (E–I), but for POm-assigned puncta analysis in L2.

Data are mean ± SEM. Except in (K and N), no differences were significant (one-way ANOVA for F, K, P, and U; unpaired t-tests for G–I, L, M, P–S, V–X; *ns*).

**SUPPLEMENTARY REFERENCES**

1.	Klimas, A., Gallagher, B.R., Wijesekara, P., Fekir, S., DiBernardo, E.F., Cheng, Z., Stolz, D.B., Cambi, F., Watkins, S.C., Brody, S.L., et al. (2023). Magnify is a universal molecular anchoring strategy for expansion microscopy. Nat Biotechnol *41*, 858–869. https://doi.org/10.1038/s41587-022-01546-1.
